# Gastropod cell atlas reveals serpin-expressing haemocytes as an ancient signature of protostome innate immunity

**DOI:** 10.64898/2026.12.18.775196

**Authors:** Camilo Muñoz Schuler, Kaja Kostanjevec, David A. Salamanca-Diaz, Jordi Solana, Pooran S. Dewari, Tim P. Bean, Tim Regan, Samuel A. M Martin, Irene Cano, Rebecca N. Lopez-Anido, Jessica A. Goodheart, Molly L. Rivers, Victoria A. Sleight

**Affiliations:** School of Biological Sciences, University of Aberdeen, Aberdeen, UK; Living Systems Institute, University of Exeter, Exeter, UK; Department of Biosciences, University of Exeter, Exeter, UK; Faculty of Geoscience and Geography, Department of Geobiology, Georg-August Universität Göttingen, Göttingen, Germany; The Roslin Institute, University of Edinburgh, Midlothian, UK; Centre for Environment, Fisheries, and Aquaculture Science (CEFAS), Weymouth, UK; Division of Invertebrate Zoology, American Museum of Natural History, New York, NY, USA; Richard Gilder Graduate School, American Museum of Natural History, New York, NY, USA

## Abstract

Molluscan haemocytes are central to innate immunity, yet their molecular identity, developmental emergence and evolutionary conservation remain poorly understood. Here, we generate a multi-stage, whole-organism single-cell atlas spanning organogenesis and larval development in the gastropod *Crepidula fornicata*. The atlas resolves major larval cell types and identifies a larval haemocyte population sharing a core immune transcriptional signature with adult haemocytes. Molecular, spatial and cytological validation establishes serpin expression as a robust marker of physiological haemocytes across life-history stages. Comparative transcriptomic and phylogenetic analyses reveal that haemocyte-associated serpins cluster within a conserved gastropod lineage, while their expression in bivalve and arthropod haemocytes supports an ancient association between serpins and protostome innate immune cells. Using a second independent haemocyte marker, we provide the first spatiotemporal map of molluscan haemocyte development, detecting their earliest appearance between late epiboly and early organogenesis and documenting their subsequent expansion throughout the larva. Finally, haemocytes and putative excretory cells are transcriptionally distinct but share selected molecular features, suggesting related developmental programmes. Together, this atlas provides a cellular resource for the molluscan phylum and establishes the developmental and evolutionary context of molluscan innate immune cells.

## Introduction

Specialised phagocytic cells are an ancient component of animal innate immunity, recognising and eliminating pathogens through phagocytosis, encapsulation and the secretion of immune effectors (Metchnikoff, 1893; Miccoli et al., 2021). In protostomes, these macrophage-like innate immune cells include arthropod and molluscan haemocytes (Smith et al., 2016), annelid and nematode coelomocytes (Boidin-Wichlacz et al., 2024), and platyhelminth reticular cells (Kangale et al., 2021). Despite their central immune function, the developmental origins and evolutionary relationships of innate immunity cell types are still unresolved outside established model organisms (Hartenstein, 2006; Li et al., 2026; Nagahata et al., 2022). Poor coverage in evolutionarily important taxonomic groups is particularly striking in molluscs, the second most species-rich animal phylum (Zhang, 2013) and a major spiralian lineage.

Haemocytes are the principal cellular effectors of molluscan innate immunity, performing phagocytosis, chemotaxis, cytotoxicity, NETosis and the secretion of immune-active molecules (Alesci et al., 2023; Le Pabic et al., 2014). Classical characterisations of molluscan haemocytes distinguish three cell types: granulocytes, hyalinocytes and blast-like cells, but whether these represent terminally differentiated cell types, developmental stages or dynamic activation states remains unresolved (de Freitas Rebelo et al., 2013; Ivanina et al., 2017; Sullivan et al., 2026). Recent integration of single-cell RNA-seq, histology and flow cytometry has revealed substantially greater molecular heterogeneity among adult oyster haemocytes, identifying seven putative subpopulations but without resolving a canonical stem-cell progenitor (De La Forest Divonne et al., 2025).

The developmental origins of molluscan haemocytes are similarly uncertain. A defined haematopoietic organ, the white body, has been described in cephalopods (Benoist et al., 2020), but no homologous structure has been identified in other molluscan lineages. Instead, haematopoietic activity has been proposed in several adult tissues, including the shell of bivalves and vascular or renal-associated tissues within the gastropod pericardial cavity (Accorsi et al., 2014; Lian et al., 2025). In embryos, haemocyte-associated gene expression suggests that haemocytes may arise shortly after gastrulation (Dyachuk et al., 2015; Lian et al., 2025), but the timing and spatial organisation of their emergence have not been directly resolved. The molecular identity, developmental origins and ontogeny of molluscan haemocytes remain major gaps in our understanding of spiralian innate immunity. Single-cell atlases provide a route to resolving cell identities and developmental states without relying on pre-existing molecular markers. Multi-stage whole-organism atlases remain scarce across Mollusca and Spiralia (Álvarez-Campos et al., 2024; Bump & Lubeck, 2023; Lassnig et al., 2026; Piovani et al., 2023; Sur & Meyer, 2021; Tanay & Sebé-Pedrós, 2021), limiting comparative analysis of cell-type development in these major animal lineages. The experimentally resolved cell-lineage fate map (Lyons et al., 2012; Hejnol et al., 2007) and accessible embryonic development of the slipper snail *Crepidula fornicata* make this species particularly well suited to linking molecular cell states with classical spiralian fate maps.

Here, we generate a multi-stage, whole-organism, single-cell atlas spanning organogenesis to larval development in the caenogastropod *C. fornicata*. By integrating single-cell and bulk transcriptomics with spatial and cytological validation, we define haemocytes across larval and adult life-history stages and suggest serpin expression as a conserved feature of protostome innate immune cells. Haemocyte marker gene localisation enables the direct observation of the earliest detectable haemocytes during development, and we further map the expansion of haemocytes through larval development, providing the first spatiotemporal description of molluscan haemocyte emergence. Finally, comparative transcriptional and spatial analyses reveal shared molecular features between haemocytes and excretory cells, suggesting a previously unrecognised developmental relationship between immune and ultrafiltration cell programmes in Mollusca.

## Results

### A comprehensive multi-stage single-cell atlas provides a cellular framework for molluscan development

We constructed a whole-organism single-cell RNA-seq atlas that integrates four developmental stages spanning embryonic to larval development in the gastropod mollusc, *C. fornicata*. Individuals from the four developmental stages were sampled in duplicate (n=2), dissociated using a modified ACME protocol, and sorted by FACS. Single-cell RNA-seq libraries were prepared using 10x Chromium v3.1 and mapped to our reference transcriptome (Supplementary Methods). Libraries were integrated without batch correction as distribution of cells indicated no obvious batch effect (Fig. 1a). The atlas includes cell types from all major systems present in gastropod larvae, in both mature and immature states (Fig. 1a-b). The multi-stage atlas includes 24,361 cells grouped in 41 clusters (Fig. 1a-b, Supplementary Data S1). An even distribution of cells from different libraries and developmental stages indicates an absence of library batch effects (Fig. 1a). Based on putative function of marker genes and WGCNA clusters, the 41 clusters were assigned to 13 broad functional groups: muscular, neuronal, foregut, midgut/hindgut, velum, ciliary bands, shell field, secretory *avil*+, secretory *wapdc*+, pigment, haemocytes, excretory and undifferentiated (Fig. 1b; Supplementary Fig. S1; Supplementary Data S2 and S3).

**Fig. 1.**
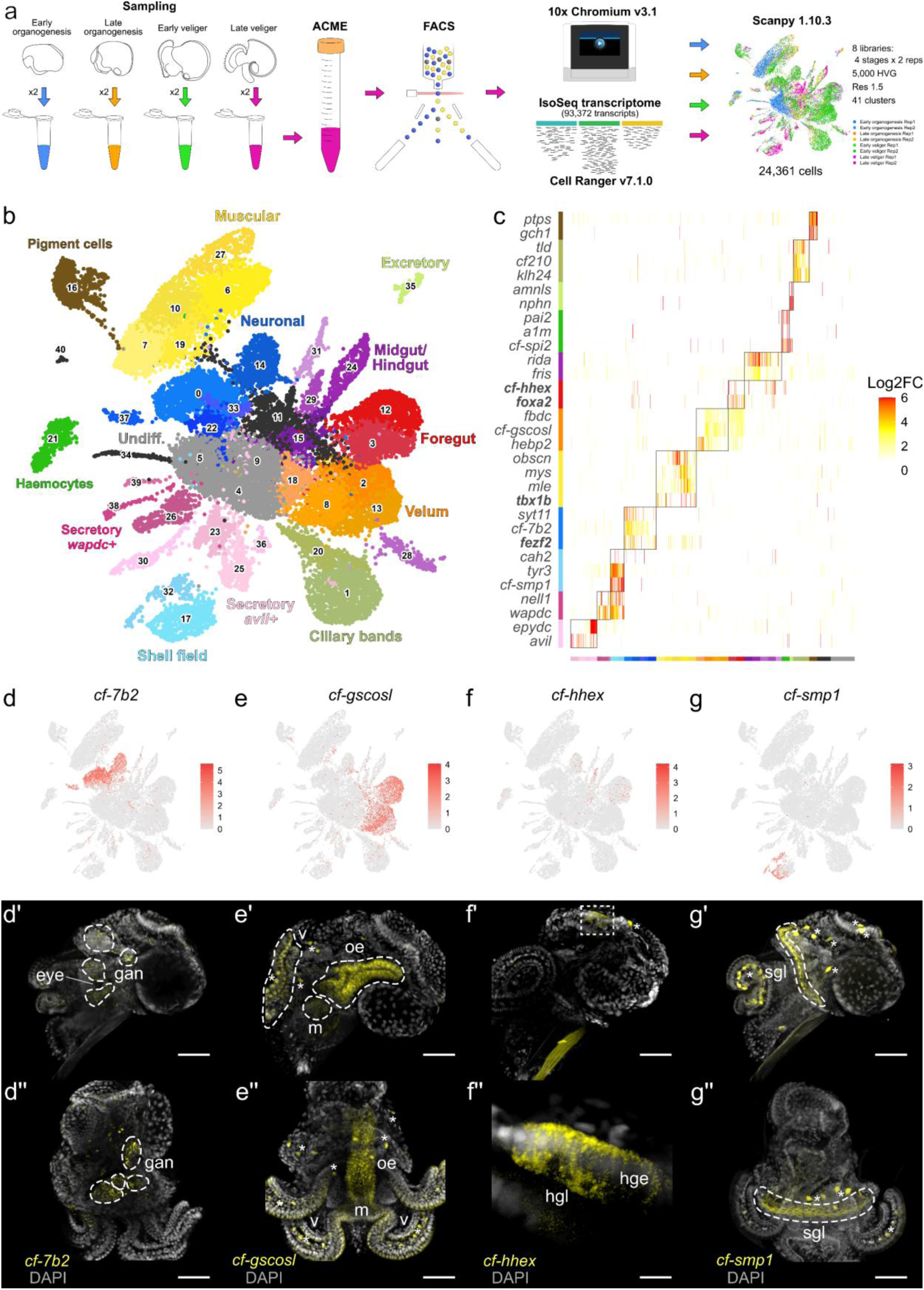
A whole-organism single-cell atlas of *C. fornicata* development from early organogenesis to late veliger. **a**, Experimental workflow. Four developmental stages were sampled in biological duplicate, producing eight single-cell libraries. Embryos and larvae were dissociated using ACME, sorted by fluorescence-activated cell sorting (FACS), and processed using the 10x Genomics Chromium platform. Reads were mapped to a published Iso-Seq reference transcriptome, and 24,361 cells were analysed using Scanpy, resolving 41 clusters at a resolution of 1.5. **b**, UMAP representation of the integrated atlas coloured by functional group annotation. **c**, Cell heatmap showing the expression of selected marker genes across the 41 clusters. Undifferentiated and uncharacterised clusters are not presented. Transcription factors are shown in bold; the coloured bar denotes cluster functional group identity. **d-g**, UMAP feature plots showing expression of representative markers for functional groups including neuronal cells (*cf-7b2*; **d**), foregut (*cf-gscosl*; **e**), midgut/hindgut (*cf-hhex*; **f**) and shell field (*cf-smp1;* **g**). Red gradient represents normalised expression of the gene. **d′–g″**, Whole-mount HCR-ISH validation of the corresponding marker genes in late veliger larvae. HCR-ISH signal is shown in yellow and DAPI-stained nuclei in grey. **d′**, **d″**, *cf-7b2* expression in the cerebral ganglia. **e′**, **e″**, *cf-gscosl* expression in the mouth, oesophagus and velum. **f′**, **f″**, *cf-hhex* expression in the hindgut; **f″** shows a magnified view of the boxed region in **f′**. **g′**, **g″**, *cf-smp1* expression in the shell gland. Dashed lines indicate annotated structures, and asterisks indicate autofluorescent cells. Images in **d′**, **e′**, **f′ and g′** are shown in left lateral orientation; images in **d″**, **e″ and g″** are shown in anterior orientation. gan, ganglia; hge, hindgut epithelium; hgl, hindgut lumen; m, mouth; oe, oesophagus; sgl, shell gland; v, velum. Scale bars, 50 µm, except **f″**, 10 µm.

The sensory and motor organs of the larva were described by the muscular, neuronal and ciliary bands groups (Fig. 1b). The muscular group was composed of clusters 6, 7, 10, 19 and 27, and characterised by the expression of the genes *obscn* involved in cytoskeleton organisation, *mys* and *mle* which code for myosin heavy and light chain respectively (Fig. 1c). The transcription factor *tbx1b* was also a marker for the muscular group (Fig. 1c). The neuronal group included clusters 0, 14, 22, 33 and 37, and were characterised by the expression of *syt11*, involved in neurotransmitter vesicle release, *cf-7b2* which codes for the neuropeptide 7B2, and the transcription factor *fezf2* (Fig. 1c). The ciliary bands group included clusters 1 and 20 and was characterised by the expression of *tld* which codes for a CUB domain-containing protein, *pls1* and *cf210* involved in cytoskeleton organisation and ciliary movement, and *klh24* involved in keratin degradation (Fig. 1c).

The neuronal group was subjected to validation through whole-mount HCR-ISH. The spatial expression pattern of *cf-7b2* in fixed late veliger individuals highlighted several ganglia, particularly near the eyes, coinciding with anatomical features of the caenogastropod neuronal network (Fig. 1d, d′ and d′′).

The digestive organs of the larvae were represented by the velum, foregut and midgut/hindgut groups. The velum group was composed of clusters 2, 8, 13 and 18, and the foregut group composed of clusters 3 and 12 (Fig. 1b). Together velum and foregut shared several markers including the cell death related gene *hebp2*, the gene *cf-gscosl* that codes for a multifunctional matricellular protein and *fbdc* that codes for a FAD-oxidase. The foregut group specifically expressed the endodermal transcription factor *foxa2*, differentiating the cell identity of both groups (Fig. 1c). Validation of *cf-gscosl* through HCR-ISH highlighted the epithelium of the anterior portion of the digestive tract, with expression in the oesophagus, the mouth and specific areas of the velum involved in trapping food (Fig. 1e, e′ and e′′). The midgut/hindgut group was composed of clusters 15, 24, 28, 29 and 31 (Fig. 1b), and characterised by the expression of genes related to toxin and iron metabolism *rida* and *fris* respectively, and the hematopoietic/digestive transcription factor *cf-hhex* (Fig. 1c). When tested by HCR-ISH, the transcription factor *cf-hhex* highlighted a small group of cells located in the hindgut epithelium of the late veliger larva (Fig.1f, f′ and f′′).

Secretory cell types included the shell field, secretory *avil*^+^, secretory *wapdc*^+^ and pigment cells (Fig. 1b). The shell field group was composed of clusters 17 and 32, characterised by the expression of the species-specific shell gland marker *cf-smp1*, and the biomineralisation marker genes *cah2* and *tyr3* (Fig. 1c). The secretory *avil*^+^ group was composed of clusters 23, 25, 30 and 36 (Fig. 1b), and was characterised by the expression of the cytoskeletal related gene *avil* and the extracellular matrix related gene *epydc* (Fig. 1c). Secretory *wapdc*^+^ was made up of clusters 26, 38 and 39 (Fig. 1b), and characterised by the expression of the shell matrix related genes *wapdc* and *nell1* (which were also expressed in the shell field cluster, Fig. 1c). The pigment cells correspond to cluster 16 only (Fig. 1b) and were enriched in genes related to pteridine pigment biosynthesis and release, such as *ptps* and *gch1* respectively (Fig. 1c). The shell field group was tested through HCR-ISH and the expression of *cf-smp1* was localised to the shell gland (Fig. 1g, g′ and g′′).

The only immune associated population was cluster 21 (Fig. 1b), annotated as haemocytes. Cluster 21 was characterised by a significant enrichment in immune genes such as *cf-spi2*, *a1m* and *pai2* (Fig. 1c). The excretory group included only cluster 35 and was characterised by expression of *nphn* and *amnls* (Fig. 1b-c). Clusters 4, 5 and 9 were considered undifferentiated due to high expression of cell division genes and genes with unspecified function (Fig. 1b, Supplementary Data S2 and S3). Similarly, due to low specificity and insufficient annotation of marker genes, clusters 11, 34 and 40 were not annotated and considered uncharacterised (Fig. 1b; Supplementary Data S2 and S3).

### Serpin-expressing molluscan haemocytes are established by the larval stage and maintained into adulthood

Embryonic and larval haemocytes highly expressed the immune-related marker *cf-spi2* retrieved from the cluster marker genes (Fig. 1c, Fig. 2a, Supplementary Data S3). HCR-ISH for *cf-spi2* in late veliger larvae revealed amoeboid shaped cells (approx. 10 µm diameter) distributed throughout the larva (Fig. 2b). Haemocytes were present in small groups and as single cells (Fig. 2b′ and b′′), matching previous morphological descriptions of adult mollusc haemocytes. The observation of haemocyte populations *in vivo* within the mollusc larva, along with the expression of immune, cell adhesion and phagocytosis markers (Supplementary Data S2 and S3), indicates that planktonic veliger larvae have a functional immune system. *cf-spi2* was also expressed in cluster 35 annotated as excretory (Fig. 1b, Supplementary Data S2 and S3). Excretory cells were therefore included in downstream analysis alongside cluster 21 (larval haemocytes) to test the excretory annotation against a haemocyte transcriptional profile and investigate whether these cell populations share molecular features suggestive of a developmental relationship.

**Fig. 2.**
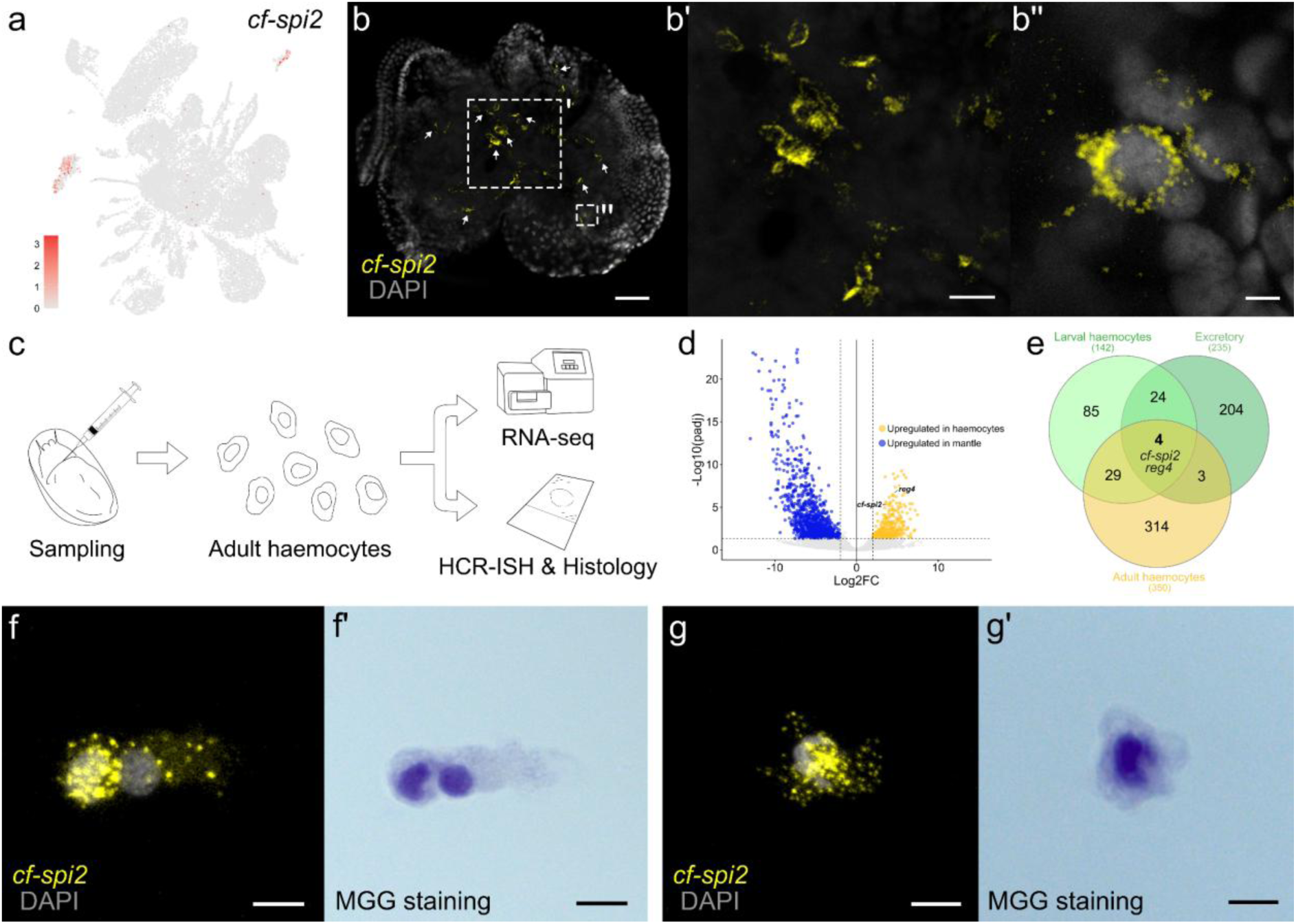
Molecular and cytological validation of larval and adult haemocytes in *C. fornicata*. **a**, UMAP feature plot showing expression of haemocyte marker *cf-spi2*. Red gradient represents normalised expression of the gene. **b–b″**, Whole-mount HCR-ISH showing *cf-spi2* expressing haemocytes distributed through the late veliger larva. HCR-ISH signal is shown in yellow and DAPI-stained nuclei in grey. Arrowheads indicate *cf-spi2*-expressing cells; dashed boxes in **b** indicate the regions enlarged in **b′** and **b′′**. Scale bars, 50 µm (**b**), 10 µm (**b′**) and 5 µm (**b′′**). **c**, Experimental workflow for the molecular and cytological characterisation of adult haemocytes isolated from haemolymph. Isolated cells were analysed by bulk RNA-seq or sequential HCR-ISH and May–Grünwald–Giemsa (MGG) staining. **d**, Volcano plot showing differential gene expression between isolated adult haemocytes and adult mantle tissue. c*f-spi2* and *reg4* are labelled among genes enriched in adult haemocytes. Dotted lines indicate the differential-expression significance thresholds. **e**, Overlap among marker genes from larval haemocytes, adult haemocytes and excretory cells. *cf-spi2* and *reg4* were shared among all three populations. **f**, **g**, HCR-ISH detection of *cf-spi2* in isolated adult haemocytes. **f**, **g,** are technical replicates. HCR-ISH signal is shown in yellow and DAPI-stained nuclei in grey. **f′**, **g′**, MGG staining of the corresponding cells following HCR-ISH, confirming haemocyte cytomorphology. Scale bars, 5 µm (**f–g′**).

The identity of larval haemocytes was confirmed by comparison to circulatory adult haemocytes from haemolymph extractions with bulk RNA-seq, HCR-ISH and histology (Fig. 2c). 350 genes were upregulated in adult haemocytes when compared against adult mantle tissue (Fig. 2d). By comparing the marker genes from larval haemocytes and larval excretory cells (Log2FC > 2), with the upregulated genes in adult haemocytes (bulk RNA-seq), four shared genes were identified: *cf-spi2*, *reg4*, *cotl1* and *tyb* (Fig. 2e, Supplementary Data S4), with *cf-spi2* and *reg4* considered as immune markers. 29 genes were exclusively shared between larval and adult haemocytes, in contrast only three genes were exclusively shared between excretory cells and adult haemocytes (Fig. 2e, Supplementary Data S4). Larval haemocytes therefore showed a clear molecular resemblance to adult haemocytes, while larval excretory cells showed a low resemblance to adult haemocytes, further supporting the excretory annotation.

Adult haemocytes from haemolymph extractions expressed *cf-spi2* in both bulk RNA-seq and HCR-ISH analyses (Fig. 2d, f and g). Decoverslipping HCR-ISH cell preps and counterstaining with haematological stain May-Grünwald Giemsa (MGG) confirmed haemocyte morphology and haematology. Cells were amoeboid and approximately 10 µm diameter (Fig. 2 f′ and g′), consistent with our observations in larval haemocytes of *C. fornicata* (Fig. 2b, b′ and b″) and further confirming that our *cf-spi2* HCR-ISHs in larvae show a broad haemocyte expression. *cf-spi2* is therefore a novel haemocytic marker for physiological haemocytes throughout the life of *C. fornicata*.

### Serpin-expressing haemocytes reveal an ancient signature of protostome innate immunity

Publicly available mollusc and fly transcriptomes and genomes were mined for serpin gene presence using HMMER (Fig. 3a, Supplementary Data S5-6). Where tissue-specific RNA-seq data were available (for haemolymph), differential gene expression analyses were performed to test for enriched serpin expression in haemocyte cells. The freshwater snail *Biomphalaria glabrata* had the most serpin genes detected (47, Fig. 3a, Supplementary Data S5) and the most serpin genes upregulated in haemocytes (7, Fig. 3b, Supplementary Data S6). *C. fornicata* had a total of 14 serpin genes detected, of which two were upregulated in haemocytes (Fig. 3b, Supplementary Data S5-6). 12 serpin genes were found in the nudibranch *Berghia stephanieae*, with 1 expressed in haemocytes (confirmed via HCR, no haemolymph data for RNA-seq analysis, Fig. 3b, Supplementary Data S5). 10 serpin genes were detected in the eastern mudsnail *Tritia obsoleta* transcriptome (no haemolymph data for RNA-seq analysis, Fig. 3b, Supplementary Data S5). Among bivalves, the highest number of serpin genes was detected in the Pacific oyster *Magallana gigas*, with 9 serpins and 1 upregulated in haemocytes (Fig. 3b, Supplementary Data S5-6). The blood clam *Tegillarca granosa* and the Yesso scallop *Mizuhopecten yessoensis* had 4 and 3 serpin genes respectively and none of them upregulated in haemocytes (Fig. 3b, Supplementary Data S5-6). In the distantly related protostome arthropod representative, the fruit fly *Drosophila melanogaster*, 30 serpins were identified, of which 6 were upregulated in haemocytes (via scRNA-seq, Fig. 3b, Supplementary Data S5). Haemocyte-associated serpin expression was detected in multiple molluscs and in an arthropod.

**Fig. 3.**
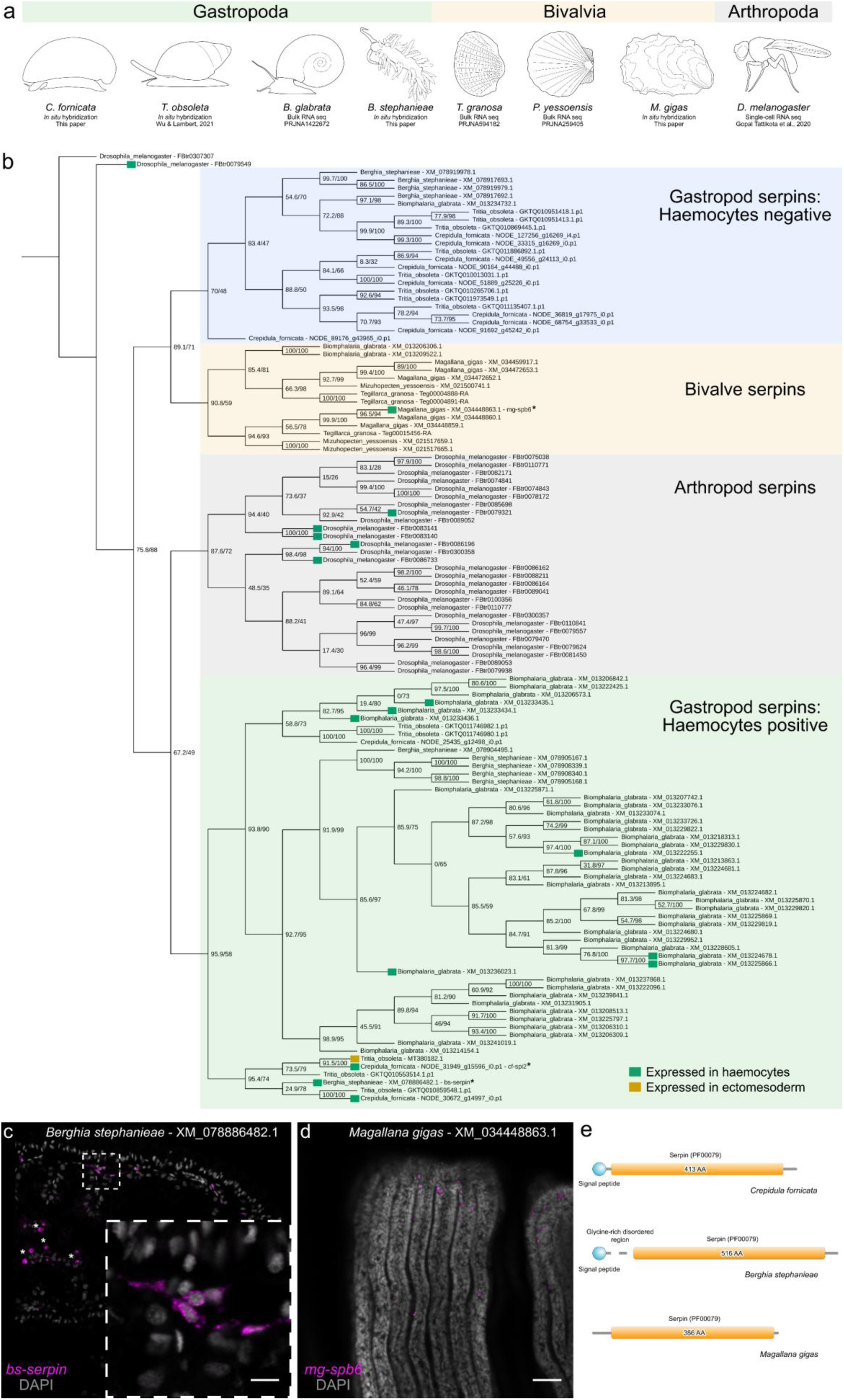
Cross-species identification of serpins expressed by mollusc haemocytes. **a**, Species selected for the Maximum-Likelihood (ML) analysis. Labels indicate the source of the transcriptomic data used to characterise serpins from each species. **b**, Amino acid tree obtained by ML analysis displayed as a cladogram of serpins from molluscs and arthropod outgroup. The tree displays serpin homology, clustering and expression pattern in haemocytes from each species. Branch support values show UFBoot (bootstrap reproducibility) and SH-aLRT (approximate likelihood ratio test) respectively. Green squares indicate serpins upregulated in haemocytes at physiological conditions. Yellow square indicates serpin with specific expression in ectomesoderm (Wu & Lambert, 2021). The phylogenetic tree is presented as a cladogram for visualisation; the corresponding tree with branch lengths proportional to sequence divergence is available in the associated GitHub repository (see Code Availability). **c**, Section HCR-ISH detection of *bs-serpin*-expressing haemocytes in ceras of *B. stephanieae* at adult stage. HCR-ISH signal is shown in magenta and DAPI-stained nuclei in grey. **d**, Whole-mount HCR-ISH detection of *mg-spb6*-expressing haemocytes in gills of *M. gigas* at juvenile stage. HCR-ISH signal is shown in magenta and DAPI-stained nuclei in grey. **e**, Annotation of the amino acid sequence topology from three validated serpins *cf-spi2*, *bs-serpin* and *mg-spb6* from *C. fornicata*, *B. stephanieae* and *M. gigas* respectively. Annotation retrieved from InterProScan. Scale bars, 10 μm (**c**) and 40 μm (**d**).

Phylogenetic analysis of serpin proteins from select molluscs and an arthropod outgroup resolved two major serpin groups, comprising mollusc-specific serpins and a broader protostome serpin group (Fig. 3b). Within the mollusc representatives, serpins broadly segregated into gastropod-associated and bivalve-associated clades. Overlaying the independent transcriptomic expression evidence onto the phylogeny revealed a striking pattern. Haemocyte-associated serpins were not randomly distributed throughout serpin diversity, but instead clustered within distinct lineages. All serpins identified as haemocyte-enriched in gastropods grouped within a serpin positive clade, whereas no members of the sister gastropod serpin lineage showed evidence of haemocyte enrichment. In contrast, bivalve haemocyte-associated serpins occupied a separate bivalve-specific clade, including the haemocyte-enriched serpin (*mg-spb6* XM_034448863.1) in *M. gigas*. Notably, haemocyte-associated serpin expression was also identified in *D. melanogaster*, indicating that the association between serpins and innate immune cells extends outside the molluscs.

To further validate haemocyte-associated serpin expression conservation beyond *C. fornicata*, we examined expression of the putative orthologues *bs-serpin* in the nudibranch *B. stephanieae* and *mg-spb6* in the bivalve *M. gigas*. HCR-ISH in *B. stephanieae* identified *bs-serpin*-expressing amoeboid cells throughout adult cerata (Fig. 3c), consistent with the morphology and distribution of molluscan haemocytes. A similar finding was confirmed in the gills of juveniles of *M. gigas*, with multiple *mg-spb6-*expressing amoeboid haemocytes distributed in the gill tissue (Fig. 3d, Supplementary Fig. S2). Comparative protein analysis further revealed conservation of the serpin domain (PF00079) (Fig. 3e). *bs-serpin* contained an extended serpin domain and a glycine-rich disordered region that was absent from *cf-spi2*, and *mg-spb6* lacked a signal peptide. Together with the phylogenetic clustering of haemocyte-associated serpins across gastropods and evidence for serpin expression in both molluscan and arthropod haemocytes (Fig. 3b), serpin-expressing haemocytes represent a conserved feature of protostome innate immunity.

### Spatial mapping reveals the emergence and expansion of molluscan haemocytes during haematopoiesis

A second independent marker for haemocytes was identified and validated using HCR-ISH. *cf-brp* was highly expressed in the haemocyte cluster (Fig. 4a) and showed a haemocyte-specific expression pattern in developing embryos and larvae (Fig. 4b-f). Larval haemocytes were therefore validated with a second marker that was then used to map the spatial localisation of haemocyte emergence and expansion through haematopoiesis for the first time in molluscs. The first haemocytes were observed at the early organogenesis stage where their distribution was restricted to the anterior region of the embryo, primarily in the rudiments of the foot and velum (Fig. 4c and c′). Haematopoiesis and the emergence of haemocytes in *C. fornicata* happened after late epiboly (Fig. 4b) and before early organogenesis, in a time window between approximately 125 hpf and 170 hpf. As development progressed, the number of haemocytes significantly increased while the overall population expanded, moving anterior to posterior and progressively populating the larvae (Fig. 4b-f). The occurrence of haemocytes was delocalised, and we did not detect an obvious single site or niche where cells emerged from. In the early and late veliger stages, haemocytes appeared to be associated with developing neural ganglia, raising the possibility of neuroimmune interactions during molluscan development (Fig. 4e-f).

**Fig. 4.**
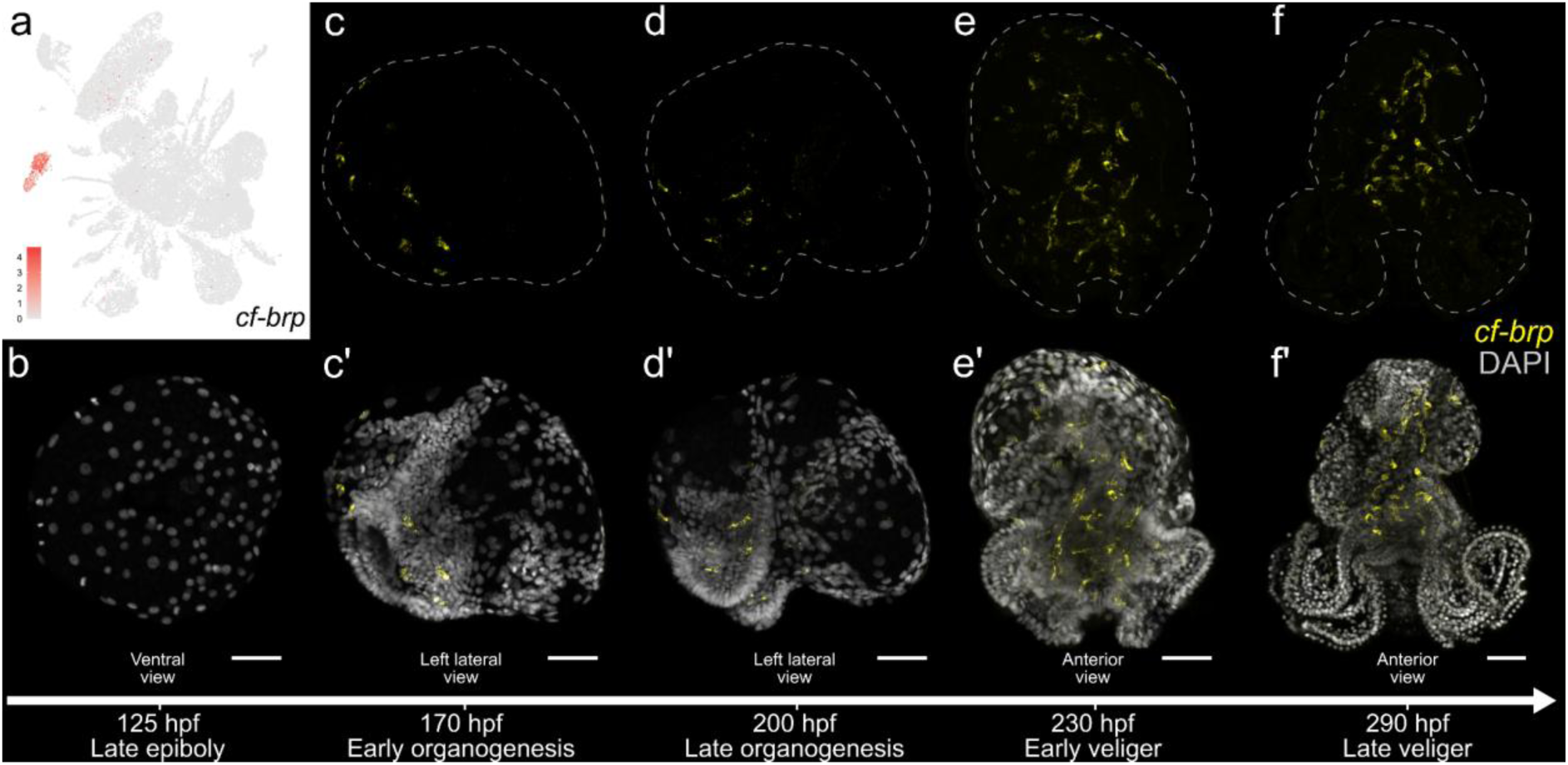
Spatiotemporal mapping of haemocytes during *C. fornicata* development. **a**, UMAP feature plot showing expression of haemocyte-specific marker *cf-brp*. Red gradient represents normalised expression of the gene. **b-f′**, Whole-mount HCR-ISH detection of *cf-brp*-expressing haemocytes across development. HCR-ISH signal is shown in yellow and DAPI-stained nuclei in grey. **b**, Late-epiboly embryo at 125 h post-fertilisation (hpf), no *cf-brp* expression was detected. **c**, **c′**, Early-organogenesis embryo at 170 hpf showing the first detected *cf-brp*-expressing cells, concentrated in the anterior region. **d**, **d′**, Late-organogenesis embryo at 200 hpf showing a broader distribution of *cf-brp*-expressing haemocytes. **e**, **e′**, Early veliger larva at 230 hpf showing an increased number and broader distribution of *cf-brp*-expressing haemocytes throughout the larval body. **f**, **f′**, Late veliger larva at 290 hpf showing *cf-brp*-expressing haemocytes distributed across multiple regions of the larva. Dashed lines in **c–f** indicate the embryonic or larval boundaries. Images are shown in ventral view (**b**), left lateral view (**c′**, **d′**) and anterior view (**e′**, **f′**). Scale bars, 40 µm (**b**) and 50 µm (**c′–f′**).

### Haemocytes and excretory cells are distinct but share selected molecular features

Focused reclustering of haemocyte cluster 21 and excretory cluster 35 resolved three haemocyte subclusters, H1–H3, and a distinct excretory subcluster, E (Fig. 5a). H1–H3 comprised 98.75% cells from the original haemocyte cluster, whereas E comprised exclusively cells from the excretory cluster (Supplementary Fig. S3). The populations also displayed distinct molecular identities. The haematopoiesis-associated transcription factors *cf-hhex* and *gata3* were restricted to H1–H3, whereas E was characterised by expression of *nphs1*, *zo1* and *amnls*, consistent with a role in ultrafiltration and reabsorption (Fig. 5b, Supplementary Data S7). Despite this separation, haemocytes and excretory cells shared expression of *cf-spi2* and *vegfr*, while *wnt1* was detected predominantly in H3 and E. These selective similarities suggest that the two cell types retain elements of a shared molecular programme despite their distinct transcriptional identities.

**Fig. 5.**
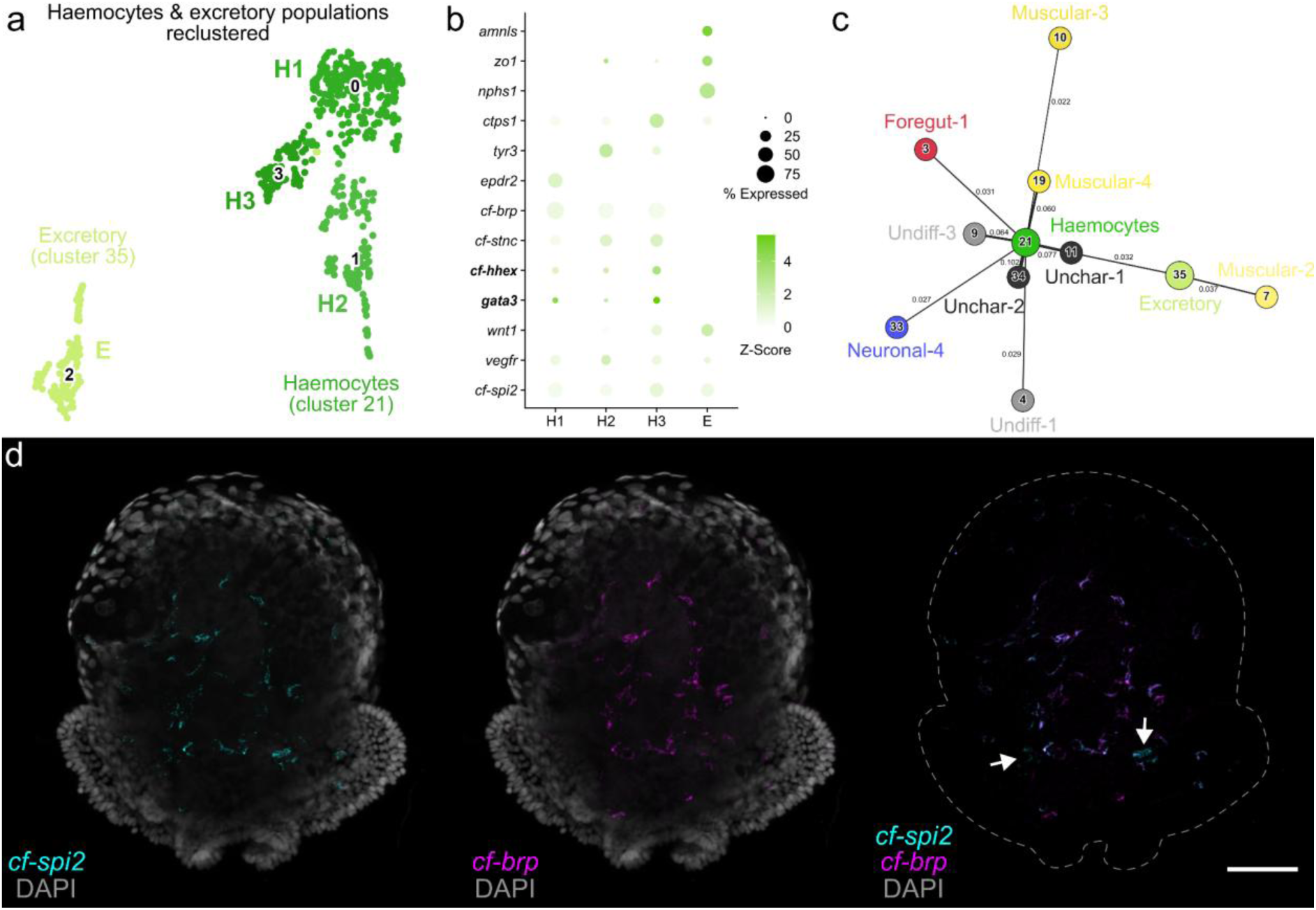
Haemocytes and excretory cells are transcriptionally distinct but share selected molecular features. **a**, UMAP representation of cells from haemocyte cluster 21 and excretory cluster 35 following subsetting and reclustering. Reclustering resolved three haemocyte populations: H1–H3, and a distinct excretory population, E. Numbers denote the corresponding subcluster labels. **b**, Dot plot showing expression of selected haemocyte-, haematopoiesis- and excretory-associated genes across H1–H3 and E. Dot size represents the percentage of cells expressing each gene, and colour represents scaled mean expression as a Z-score. Gene symbols shown in bold denote transcription factors. **c**, Focused PAGA graph showing transcriptional connectivity among haemocytes, excretory cells and neighbouring atlas clusters at a connectivity threshold of 0.02. Nodes represent cell clusters, and edge labels show PAGA connectivity scores. No direct connectivity was detected between haemocyte cluster 21 and excretory cluster 35, whereas uncharacterised cluster 34 showed the strongest connectivity with haemocytes. For visual clarity, a focused PAGA was used instead of the global PAGA (Supplementary Fig. S4). **d**, Multiplexed whole-mount HCR-ISH showing expression of the shared marker *cf-spi2* in cyan and the haemocyte-specific marker *cf-brp* in magenta in an early veliger larva. Individual haemocytes co-express *cf-spi2* and *cf-brp*, whereas paired bilateral structures indicated by arrows express *cf-spi2* without detectable *cf-brp*. DAPI-stained nuclei are shown in grey; the dashed line indicates the larval boundary. The larva is shown in anterior view. Scale bar, 50 µm.

PAGA detected no direct connectivity between the haemocyte and excretory populations (Supplementary Fig. S4), even at a low connectivity threshold (0.02), providing no evidence for an intermediate transcriptional state during the stages examined (Fig. 5c). Cluster 34 showed the strongest connectivity with haemocytes, identifying it as a developmentally related population and a putative candidate for a haemocyte progenitor. Multiplexed HCR-ISH independently confirmed the presence of distinct *cf-spi2*-expressing populations in early veliger larvae (Fig. 5d). Individual haemocytes co-expressed *cf-spi2* and the haemocyte-specific marker *cf-brp*, whereas paired bilateral structures above the eyes expressed *cf-spi2* but lacked detectable *cf-brp*. The position and elongated morphology of these *cf-spi2*⁺/*cf-brp*⁻ structures are consistent with larval excretory cells. Together, these analyses distinguish haemocytes from a putative ultrafiltration population while revealing selected molecular features shared between the two cell types.

## Discussion

### Placing molluscan development in a cellular and molecular context

Here we present a multi-stage, whole-organism single-cell atlas spanning embryonic and larval development in the gastropod *Crepidula fornicata*, providing a framework for investigating cell-type diversity and developmental dynamics in molluscs, the second most species-rich animal phylum and a major spiralian lineage. Building on recent advances in molluscan developmental single-cell profiling (Piovani et al., 2023; Salamanca-Díaz et al., 2022; Lassnig et al., 2026), our replicated experimental design and extensive cellular sampling capture a broad diversity of cell types and transcriptional states across development. Our atlas also complements extensive experimental lineage-tracing studies in *C. fornicata* (Conklin, 1897; Hejnol et al., 2007; Lyons et al., 2012). Whereas classical lineage tracing establishes the developmental origins and trajectories of cells, our approach identifies cell types through their transcriptional profiles and validates their identities through spatial localisation. Together, these complementary approaches provide opportunities to connect molecular cell identities and developmental states with experimentally established cell-lineage trajectories in *C. fornicata*.

Beyond validating known larval tissues, the atlas identified previously unresolved cell populations with putative roles in secretion, shell formation and pigmentation. Two secretory groups were identified: *avil*⁺ cells, enriched in genes associated with mucus production and secretion (Cerullo et al., 2023; Du et al., 2017; Gerdol et al., 2017), and *wapdc*⁺ cells, expressing genes associated with shell formation and biomineralisation (Batzel et al., 2022; Futagawa et al., 2026; Suzuki, 2020). We also identified a putative pteridine-producing pigment cell population expressing *ptps*, *gch1* and genes associated with pigment granule formation, consistent with pteridine pigmentation described in other spiralians (Thöny et al., 2000; Fischer & Dorresteijn, 2004; Pende et al., 2020; Liu et al., 2026; Stenger et al., 2021).

A notable absence in our atlas is a cardiac annotation, despite a visible beating heart being present by the late veliger larval stage. The minimal structure of an animal heart consists of cardiomyocytes, endothelial cells, fibroblasts and neural cells, with cardiomyocytes as the main cell type that represents distinctive heart identity (Lian et al., 2026). Our atlas contained five clusters of muscle cells and, although the muscle identity is clear, coarse clustering could shadow smaller subtypes like cardiomyocytes (Fig. 1b). The presence of endothelial cells in spiralians is still a matter of debate. While annelids do not exhibit true endothelial cells in their blood vessels (Monahan-Earley et al., 2013), putative endothelial cells from molluscs have been reported (Styfhals et al., 2022; Wang et al., 2025). The absence of a cardiomyocyte or endothelial cluster is also observed in the first two mollusc developmental whole-organism atlases (Piovani et al., 2023; Salamanca-Díaz et al., 2022), raising the heart as a challenging organ to identify during mollusc development, likely due to knowledge gaps regarding its molecular characteristics or technical limitations related to cell capture (Wu et al., 2018). Nonetheless, the ability of our atlas to resolve the major anatomical systems of the developing larva, of identifying previously undescribed cell populations and of capturing both immature and mature developmental states, demonstrates the power of single-cell approaches in molluscan developmental biology. As molecular resources continue to expand across molluscs, our work will provide an important foundation for cell type annotations and reconstructing developmental trajectories across this major animal phylum.

### Serpins define a conserved molecular signature of protostome innate immunity

To date, the molecular characterisation of molluscan haemocytes is limited primarily to data from adult animals and single species. Multi-stage cross-species molecular comparisons and pan-haemocyte markers are lacking, impeding the evaluation of innate immunity evolution as well as the accurate identification of haemocytes when species or developmental stages differ from the available reports. To overcome the lack of general marker genes for haemocytes, we directly compared gene expression between larval and adult haemocytes, unveiling a core immune transcriptional signature shared across life history stages. Genes coding for complement domain containing proteins (Li et al., 2019; Wang et al., 2017), integrins (Lv et al., 2019; Terahara et al., 2006), alpha-2-macroglobulins (Borisova & Gorbushin, 2014; Xie et al., 2026), c-type lectins (Gorbushin & Borisova, 2015; W. Wang et al., 2018) and proteases (Gerdol et al., 2019; Xiong et al., 2006) have been previously reported in adult mollusc haemocytes, and were expressed by both larval and adult haemocytes of *C. fornicata* (Supplementary Data S2-3 and S6). Stanniocalcin (*cf-stnc*), which in vertebrates is an important factor in haematopoiesis and angiogenesis (Law & Wong, 2013; Serlachius et al., 2002), was also a strong cross-stage marker for haemocytes (Fig. 5b, Supplementary Data S2). Most strikingly, *cf-spi2*, a member of the highly conserved superfamily of serine protease inhibitors found in all animals (Law et al., 2006), emerged as a cross-stage and cross-species haemocyte marker. *cf-spi2* expression was detected in physiological haemocytes using bulk RNA-seq, scRNAseq and HCR-ISH, and cellular identity was further validated by conventional haemocyte cytology, providing independent molecular and morphological validation of haemocyte identity across larval and adult stages (Fig. 2). Previous molluscan adult haemocyte challenge experiments have identified serpins, and their expression was hypothesised to represent an immune effector function (Bathige et al., 2015; Carroll & Coyne, 2021; Castellanos-Martínez et al., 2014). In the caenogastropod *T. obsoleta*, a serpin gene, which clusters very closely with *cf-spi2* in our phylogenetic analysis, is specifically required to form the ectomesoderm (Wu & Lambert, 2021). In mammals, Spi2A is required for haematopoietic progenitor and mature blood-cell maintenance (Li et al., 2014; Nobs et al., 2024). Outside of their known role in animal immunity, serpins can regulate developmental processes (Ligoxygakis et al., 2003), supporting our hypothesis that serpin has a function in regulating the identity of molluscan haemocytes and explaining its expression across species, life-history stages and challenge states.

A previous phylogenetic analysis placed molluscan serpins within a larger group containing annelid and arthropod sequences (Spence et al., 2021), but the evolution of serpins within molluscs and the evolutionary significance of haemocyte association across protostomes was undescribed. By integrating serpin phylogeny with independent haemocyte-expression data, we show that haemocyte-associated serpins are not randomly distributed and instead show a distinct phylogenetic clustering. Most strikingly, all haemocyte-enriched gastropod serpins grouped in a single clade spanning deeply divergent caenogastropod and heterobranch lineages, whereas the sister gastropod clade contained no haemocyte-enriched serpins (Fig. 3b). This association was independently supported by the HCR-ISH expression of the orthologues *cf-spi2* and *bs-serpin* in haemocytes from *C. fornicata* and *B. stephanieae*, respectively. The conservation of haemocyte-associated serpin expression across gastropod life history stages, physiological and pathophysiological states, and evolutionary distance, suggests that serpins represent more than taxon-specific or challenge-responsive immune effectors. Instead, serpin expression may form part of a deeply conserved molecular programme. Together with evidence for serpin expression in bivalve and arthropod haemocytes, our findings support an ancient association between serpins and protostome innate immunity.

Notably, the gastropod *B. glabrata* possessed an unusually large and phylogenetically diverse serpin repertoire, including several haemocyte-associated sequences and two serpin sequences that clustered with the bivalve serpins (Supplementary Data S5-6), suggesting lineage specific subfunctionalisation and neofunctionalization of serpins. Broader taxonomic sampling and formal gene-family expansion analyses will be required to determine how serpin repertoires have evolved across molluscs. The association between serpin expression and haemocytes was less consistent among the three sampled bivalves, with haemocyte enrichment detected only in *M. gigas* (Supplementary Data S6). Serpin expression variation may reflect lineage-specific diversifications in bivalve haemocytes. For example, one bivalve species in our analysis, *T. granosa,* has evolved haemoglobin-expressing haemocytes (Yang et al., 2024; Bao et al., 2021).

### Early haemocyte emergence provides new insight into molluscan haematopoiesis

Using the novel haemocyte markers identified here, we conducted the first description of haemocyte emergence through developmental time in this phylum. Haemocytes first emerged between late epiboly and early organogenesis (∼125–170 hpf) (Fig. 4 b, c, c’). This timing is broadly comparable to the earliest haematopoietic events in vertebrates (Palis & Yoder, 2001; Sommer & Gomez Perdiguero, 2024) and other invertebrates (Evans & Banerjee, 2003; Holz et al., 2003; Crozatier & Meister, 2007), although the embryonic origins and developmental mechanisms may differ substantially among bilaterians and remain open questions in many major lineages. Our whole-mount HCR-ISH experiments further allowed us to provide spatial context for molluscan haematopoiesis. While the first appearance of haemocytes was localised to the anterior region of the embryo (Fig. 4c and c’), cells were consistently dispersed and mesenchymal in appearance. Haemocyte distribution and expansion did not reveal an obvious single site of embryonic haematopoiesis. The dispersed appearance of early molluscan haemocytes is spatially reminiscent of multi-site primitive haematopoiesis in vertebrates, where blood cells are specified in multiple, independent mesodermal regions simultaneously (Canu & Ruhrberg, 2021; Ferkowicz & Yoder, 2005). Our data do not distinguish separate primitive and definitive waves but the absence of an obvious single site of emergence provides the first developmental insight into molluscan haematopoiesis and establishes a basis for testing the relationship between embryonic haemocyte emergence and the diverse haematopoietic sites proposed in adults, including the pericardial cavity (Accorsi et al., 2014; Sullivan et al., 2026), the gills (Sodeyama et al., 2023), the digestive system (Dyachuk, 2016) and the shell (Lian et al., 2025).

### Conserved molecular programmes suggest a developmental and evolutionary relationship between haemocytes and excretory cells

An unexpected and novel observation in our atlas was the expression of *cf-spi2* in larval excretory cells. Expression of *nphn* and *zo1*, which encode components of the ultrafiltration slit apparatus, was restricted to the excretory cluster (Figs. 1c and 5b), supporting an excretory identity (Gąsiorowski et al., 2021). Meanwhile, haemocyte associated transcription factor expression of *cf-hhex* (Jackson et al., 2017; Migueles et al., 2017; Paz et al., 2010) and *gata3* (Frelin et al., 2013; Song et al., 2018) was restricted to the haemocyte cluster. When subset and reclustered together, haemocytes and excretory cells continued to form distinct clusters and intermediate transcriptional states connecting the two populations were not detected (Fig. 5a). The selective molecular overlap of the haemocyte and excretory cluster, including expression of *cf-spi2*, *reg4*, *wnt1* and *vegfr* (Canu & Ruhrberg, 2021) (Fig. 5b), is therefore not a misclassification and instead indicates a retention of a conserved developmental programme. This interpretation is consistent with lineage-tracing studies in *C. fornicata*, where mesenchymal cells in the embryo, potentially including haemocytes and the larval kidney, arise from related descendants of the 4d mesentoblast (Hejnol et al., 2007; Lyons et al., 2012). Although the precise identity of the excretory group remains unresolved, expression of slit apparatus genes and the particular morphology displayed by HCR-ISH are consistent with an ultrafiltration cell type, such as terminal and tubular cells of the protonephridia, or dispersed rhogocytes, which develop from terminal cells (Haszprunar & Ruthensteiner, 2000; Bartolomaeus & Quast, 2005; Ruthensteiner et al., 2025; Fahrner & Haszprunar, 2002; Stewart et al., 2024). Together, these findings suggest that molluscan haemocytes and excretory cells diverge from related mesodermal programmes while retaining selected molecular features. Resolving this relationship will provide broad insight into the developmental and evolutionary diversification of immune and ultrafiltration cell types in the Spiralia.

Collectively, our multi-stage atlas provides a cellular and molecular reference for molluscan development and reveals the early emergence, evolutionary conservation and putative developmental origins of molluscan haemocytes. By identifying robust haemocyte markers and placing these cells within developmental, spatial and phylogenetic contexts, this study establishes a foundation for resolving the evolution of innate immunity in protostomes.

## Data Availability

The raw single-cell RNA sequencing libraries and processed matrices produced in this study, along with the reference transcriptome, were deposited in Gene Expression Omnibus (GEO) under the accession code: GSE359806. mRNA sequences of genes characterised in this study were deposited in GenBank (NCBI) under the accessions: QB509688-QB509693.

## Code Availability

Code for phylogenetic analyses (including trees with branch lengths) as well as all R and Python pipelines are available at GitHub (https://github.com/SleightLab/Cfornicata_scRNAseq).

## Methods

### Experimental design and animal/tissue sampling

To generate single-cell libraries, developmental stages of *C. fornicata* corresponding to four key time points were sampled: early organogenesis (∼170 hpf), late organogenesis (∼200 hpf), early veliger (∼230 hpf) and late veliger (∼290 hpf). Each sample was a pool of approximately 2,000 sibling whole embryos from each separate developmental stage. Each stage had two samples (n=2). Staging was performed as per Conklin, (1897) and Lyons et al., (2015).

For histology, HCR-ISH and bulk RNA-seq, whole larvae and adult tissues from *C. fornicata* were collected. Larvae at post-gastrulation (∼125 hpf), early organogenesis (∼170 hpf), late organogenesis (∼200 hpf), early veliger (∼230 hpf) and late veliger (∼290 hpf) were sampled by relaxing them in a saturated chlorobutanol solution and then fixed by incubating in PFA 4% in 0.2 µm Filtered Sea Water (FSW) at 4°C overnight. After incubation, PFA 4% was removed and samples were stored in a high-SDS-hybridisation buffer at −20°C.

For haemocyte collection, aliquots of 500 µL of haemolymph were extracted from the foot using a sterile plastic syringe and a 27G x 3/4’’ needle and kept on ice. For HCR-ISH and histology, the cold aliquots were immediately centrifuged (1,000 x g, room temperature, 10 minutes) and haemolymph was concentrated by removing half of the supernatant and resuspending. 10 µl aliquots of concentrated haemolymph were placed on a microscope slide and incubated in a humid chamber for 15 minutes for the cells to attach to the surface. After incubation, the supernatant was removed, and PFA 4% in FSW was added for 20 minutes to fix the cells. Fixed cells were washed using SSCT 5x prior to HCR-ISH.

For RNA extraction, haemocytes were separated from the haemolymph by centrifugation (8000 x g, room temperature, 1 minute). The supernatant was discarded, and the resulting pellet of haemocytes was frozen using liquid nitrogen, then stored at −80°C for preservation. Adult mantle was sampled as per Jordan et al., (2026).

For HCR-ISH in *B. stephanieae* adults, individuals were collected from a continuous culture in the Goodheart lab at the American Museum of Natural History (New York, New York) and fixed with 4 % paraformaldehyde following the protocol in Goodheart et al. (2025). Fixed samples stored in 100% ethanol were then embedded into wax, and sectioned as described in Goodheart et al. (2025), following the protocol from Criswell & Gillis, (2020).

For whole-mount HCR-ISH in *M. gigas*, juvenile oysters were shucked from their shells and fixed by incubating them in PFA 4% in FSW at 4°C overnight. After incubation, PFA 4% was removed and samples were stored in high-SDS-hybridisation buffer at −20°C.

### Cell dissociation and FACS

Each developmental stage sample from *C. fornicata* was dissociated into suspensions of single cells and then fixed using a modified version of the ACME protocol (García-Castro et al., 2021). Late veliger samples were compressed between two glass slides to break the larval shells. The dissociation used a two-step mix of enzymes to break up the tissue. The first enzyme mix was composed of elastase (final concentration 5 U/mL, Merck), collagenase (final concentration 4 mg/mL, Merck), dispase (final concentration 1 U/mL, Merck) and hyaluronidase (final concentration 600 U/mL, Merck), suspended in marine snail-modified PBS (sPBS). The second enzyme mixture was composed of Trypsin 2.5% (4.9 mg/mL, Fisher) and EDTA (3.65 mg/mL, Merck). Digestion was performed until complete disassembly of tissue was observed.

After dissociation, sPBS was added to the suspension and samples were centrifuged (1000 × g, 4 °C, 5 minutes). The supernatant was discarded, and the pellet was resuspended in sPBS-ACME (modified ACME). Subsequently, ice cold methanol was added dropwise, and the suspension was incubated to permeabilise and fix the cells (ACME-fixed). ACME-fixed cells were washed by pelleting and resuspension (1000 g at 4°C, 5 mins) and filtered twice through 100 µm and 40 µm sterile cell strainers. The final pellet was resuspended in a 9:1 solution of sPBS and DMSO and cryopreserved at −80°C.

The cryopreserved ACME-fixed samples were thawed on ice and centrifuged (1000 g, 4°C, 5 minutes). The pellet was washed using sPBS and resuspended in a staining solution containing 1% BSA, 62 µg/ml Concanavalin-A conjugated with Alexa Fluor 488 (250 µg/mL working solution, Invitrogen), and 17 µM DRAQ5 (5 mM stock solution, eBioscience). Stained cells were visualised on an Attune NxT or sorted using a BD Influx™ cell sorter at 4°C. Cell sorting was performed on a BD InFlux v7 cell sorter using BD FACS Software v1.2.0.142 (BD Biosciences). DRAQ5-positive, Concanavalin-A-positive single-cells yielded approximately 110,000 cells per tube.

### 10x Genomics library preparation and sequencing

The cryopreserved ACME-fixed samples were thawed and aliquots carrying around 10,000 suspended cells were collected (according to cell concentration reported from FACS). Cells from each suspension were washed with sPBS by pelleting and resuspending twice (1000 g, 4°C, 5 mins). The final aliquot concentration in each sample was 1,200 cells/µl prior to 10x Genomics.

Single-cell RNA-seq libraries for each sample were generated through the 10x Genomics Chromium Single Cell 3′ Gene Expression v3.1 kit (10x Genomics), following the protocol of the manufacturer for GEM (Gel Bead-in-Emulsion) generation, reverse transcription, cDNA amplification, and purification. Libraries were prepared with Illumina single-indexed Chromium i7 indices, pooled two-plex per flow cell and sequenced on an Illumina NextSeq 500 using v2.5 chemistry with the following read configuration: 126 bp Read 1, 126 bp Read 2, and an 8 bp index read. Each pooled library generated approximately 300 million reads, corresponding to ∼150 million paired reads per sample. Raw data is available in Gene Expression Omnibus (GEO) under the accession code: GSE359806.

### Reference transcriptome annotation

A previously published reference transcriptome for *C. fornicata* was annotated and used as the reference for all analyses in this paper (Jordan et al., 2026). The reference transcriptome was previously generated by integrating high-accuracy short-read RNA-seq data with full-length PacBio Iso-Seq transcripts. The transcriptome was annotated according to the Trinotate pipeline set on default parameters (Bryant et al., 2017) and including the analyses TransDecoder 5.5.0, BLAST 2.14.1, HMMER 3.1b2, emapper 2.1.12, TMHMM 2.0c, SignalP 6.0 and GO/KEGG. Additionally, annotations using the RefSeq non-redundant (nr) protein database Release 228 (Pruitt et al., 2005) and the transcription factor database from MolluscDB 2.0 (Liu et al., 2025) were performed using Diamond 2.1.8 and BLASTX 2.14.1 respectively (Buchfink et al., 2021; Camacho et al., 2009). Transcript IDs of *C. fornicata* for genes described in this paper are provided (Supplementary Data S8).

### Single-cell analysis and generation of marker genes

The quality of the single-cell RNA-seq libraries was assessed using FastQC 0.12.1. Adaptor sequences were trimmed away from the libraries using Trimmomatic 0.39 (Bolger et al., 2014). The libraries were cleaned from ribosomal RNA sequences using Bowtie2 2.5.4 (Langmead & Salzberg, 2012).

Clean libraries were mapped against the reference transcriptome using 10x Genomics Cell Ranger 7.1.0 (Zheng et al., 2017). The output expression matrices were loaded into Scanpy 1.10.3 (Wolf et al., 2018). Expression matrices are available in Gene Expression Omnibus (GEO) under the accession code: GSE359806. First, each library was filtered through the function sc.pp.filter_cells to remove potential degraded cells and doublets by using thresholds for cells expressing less than 200 genes, containing less than 500 counts and over 10,000 counts (Supplementary Fig. S5). The filtered datasets were integrated into a single object using ad.concat, and then normalised using sc.pp.normalize_total and sc.pp.log1p, using a normalisation factor of 10,000. Highly variable genes (HVG) were defined using sc.pp.highly_variable_genes, where the 5,000 top variable genes were selected. The data was scaled using sc.pp.scale set to a maximum value of 10.

To perform Uniform Manifold Approximation and Projection (UMAP), principal component analysis (PCA) was performed using sc.tl.pca to calculate the first 30 principal components (PCs). 30 PCs were used in all downstream analyses. A k-nearest-neighbour graph (KNN) was constructed using sc.pp.neighbors set on 15 neighbors. UMAP was run with sc.tl.umap using the KNN graph as input. Leiden clustering was performed with sc.tl.leiden at a resolution of 1.5. The UMAP plot produced with sc.pl.umap allowed visual inspection of the clustering results. All outputs from the Scanpy pipeline were stored in a single AnnData object to facilitate further analyses. The AnnData object and code for processing are available at our GitHub page (see Code Availability).

Marker genes for each cluster were retrieved using sc.tl.rank_genes_groups through the Wilcoxon rank-sum test and exported as a spreadsheet (Supplementary Data S3). Cluster identity was assigned by manually inspecting the top markers for each cluster, from highest to lowest expression, inferring cell identity based on published literature and putative function of genes.

Transcriptomic connectivity between clusters was assessed through Partition-based Graph Abstraction (PAGA) analysis. Using the function sc.tl.paga at a threshold of 0.25, a global PAGA for the whole atlas was generated to evaluate the developmental connections of all clusters (Supplementary Fig. S4). As cluster 21 (haemocytes) and cluster 35 (excretory) showed absent connectivity, a second focused PAGA plot was produced by selecting only the neighbors of haemocytes and excretory cells and setting a threshold of 0.02 to detect weak connections (Fig. 5c). The network was arranged using the Kamada-Kawai layout. Code for processing is available at our GitHub page (see Code Availability).

To further analyse the relationship between haemocytes and excretory cells, both populations were subset from the main atlas by extracting processed cells and restoring log-normalised expression. The subset data was treated similarly to the global atlas, selecting 5,000 HVG and scaling to a maximum value of 10. 30 PCs were calculated; however, 20 PCs were used in the downstream analyses. For the KNN graph, 10 neighbors were used due to the smaller size of the dataset compared to the global atlas. For the same reason, the clustering resolution selected was 0.2. The UMAP plot and marker genes were generated identically as the global atlas. Code and data are available at our GitHub page (see Code Availability).

The R package Weighted Gene Co-expression Network Analysis (WGCNA 1.74) (Langfelder & Horvath, 2008) was employed to support the annotation of clusters that lacked validation following previous methodology adapted to our dataset (Salamanca-Díaz et al., 2025). Genes with fewer than 150 total counts across all clusters were filtered out from the analysis. A soft-thresholding power of β = 6 was selected based on a scale-free topology model fit (Supplementary Fig. S6). The activity of each module obtained was used to help corroborate cluster annotations and increase detection of marker genes. Code for processing is available at our GitHub page (see Code Availability).

### Bulk RNA-seq and differential gene expression analysis

RNA was extracted from adult haemocytes and adult mantle from *C. fornicata* using the RNAqueous-Micro Total RNA extraction Kit (Thermo Fisher). Smart-seq2 was employed to create cDNA libraries, involving 10 cycles of amplification. The libraries were barcoded, pooled into three replicates each and subjected to paired-end sequencing with a read length of 150 bp using a NovaSeq 6000 sequencer (Novogene). Libraries are available in Sequence Read Archive (SRA) under the accession code: PRJNA1333917.

The RNA-seq data yielded from haemocytes (n=4) and adult mantle (n=3) were inspected using FastQC 0.12.1 and then trimmed using Trimmomatic 0.39 (Bolger et al., 2014) to remove adapter sequences. The trimmed libraries were mapped against the reference transcriptome using RSEM 1.3.3 set to the bowtie2 algorithm in paired-end mode. The raw counts obtained for each sample were loaded in R using the R package DESeq2 1.44.0 (Love et al., 2014). A differential gene expression analysis was performed to find transcripts that were upregulated in haemocytes compared to the mantle. Haemocyte-upregulated genes were then considered adult haemocytes marker genes. The analysis was run under a negative binomial distribution model with a Wald test and p-values were adjusted for multiple testing using the Benjamini-Hochberg method to control the false discovery rate. Cut-offs for statistical significance (FDR ≤ 0.05) and magnitude were used (log2FC > 2). Code is available at our GitHub page (see Code Availability).

### Serpin identification, expression and phylogenetic analysis

Mollusc serpins were identified using a two-step approach. The tool jackhmmer from HMMER 3.4 (Eddy, 2011) was used to detect putative serpin homologs in a database of mollusc proteins (including *D. melanogaster* later used as outgroup) using the predicted amino acid sequence from the *C. fornicata* serpin gene *cf-spi2*. The software was run with three iterations and an e-value threshold of 1 × 10^-5^. The candidates were filtered to retain only true serpins, defined here as sequences whose sole functional domain is serpin (PF00079), by scanning the sequences against the Pfam database using hmmscan from HMMER 3.4 with default settings. True serpins from the molluscs *C. fornicata*, *T. obsoleta* (including *To-serpin* from Wu & Lambert, 2021), *B. glabrata*, *B. stephanieae* (including *bs-serpin* from Lopez-Anido et al., 2026), *T. granosa*, *M. yessoensis*, *M. gigas* and the arthropod *Drosophila melanogaster* were identified.

Previously publicly available RNA-seq data was used to test haemocyte-enriched expression in the same species as above: *B. glabrata* (haemocytes n=3 vs mantle n=1) (Bioproject PRJNA1422672), *T. granosa* (haemocytes n=3 vs mantle n=3) (Bioproject PRJNA594182), *M. yessoensis* (haemocytes n=2 vs mantle n=3) (Bioproject PRJNA259405) and *M. gigas* (haemocytes n=3 vs mantle n=3) (Bioproject PRJNA1235595). Upregulated serpins from *D. melanogaster* were extracted from publicly available single-cell atlas for the fly haemolymph (Tattikota et al., 2020).

All the true serpins identified were subjected to a maximum-likelihood (ML) phylogenetic analysis. The sequences were aligned using MAFFT 7.526 (Katoh & Standley, 2013), with the L-INS-I algorithm set on local pair and a maximum of 1000 iterations. trimAl 1.5.rev1 improved the alignment by trimming gaps produced due to sequence length differences, using the automated1 heuristic (Capella-Gutiérrez et al., 2009). The optimised alignment was used for the ML analysis, which was carried out using IQ-TREE 3.1.2 (Wong et al., 2026). IQ-TREE performed model finding through Model Finding Plus (MFP). The analysis was carried out selecting the Q.PFAM+I+G4 amino acid substitution model. Branch support was assessed using 1,000 ultrafast bootstrap replicates and 1,000 SH-like approximate likelihood ratio test replicates. The output tree file was visualised using TreeViewer 2.2.0, selecting FBtr0307307 from *D. melanogaster* as the outgroup by candidate testing, and nodes indicating UFBoot and SH-aLRT values. Topological annotation of amino acid sequences for the serpins *bs-serpin*, *cf-spi2* and *mg-spb6* was retrieved using InterProScan 5 (Jones et al., 2014). Phylogenetic tree data, full branch-length trees and analysis code are available at our GitHub page (see Code Availability).

### Spatial marker gene validation by HCR-ISH

HCR probes targeting the genes *cf-7b2*, *cf-brp*, *cf-gscosl*, *cf-hhex*, *cf-smp1*, *cf-spi2* and *mg-spb6* mRNA were designed and supplied by Molecular Instruments. HCR-ISH 3.0 was performed following a previously established protocol with minor modifications (Ahuja et al., 2023). For whole-mount hybridisation, *C. fornicata* samples stored in High-SDS-hybridisation buffer were thawed to 37°C. For hybridisation, 5 µl of the haemocyte probes *cf-spi2* and *cf-brp* were used, while for the remaining probes (*cf-7b2*, *cf-smp1*, *cf-gscosl* and *cf-hhex*) only 3 µl of probe were used. Individuals were incubated in probe solutions in hybridisation buffer (Molecular Instruments) for 3 days at 37°C. Samples were washed at room temperature following manufacturers recommendations and incubated in amplification buffer (Molecular Instruments) for at least 20 minutes. Aliquots of hairpin 1 (H1) and hairpin 2 (H2) matching the volume of each probe in a 1:1 ratio, were exposed to 95°C for 90 seconds and then snap-cooled by incubating them in the dark at room temperature for 30 minutes. After snap-cooling, H1 and H2 were mixed in amplification buffer and added to the samples. The suspension was incubated overnight in the dark at room temperature. The following day, embryos were washed in 5x SSCT buffer, mounted DAPI Fluoromount-G (Southern Biotech, 0100-20) and incubated overnight at 4°C in the dark. Imaging was processed using a Zeiss Axio confocal microscope using 20x and 40x immersion oil objectives. Z-stacks were acquired using ZenBlack software (Zeiss) and processed in ZenLite 3.12 (Zeiss).

A similar approach was followed to test the expression of *cf-spi2* in adult haemocytes from *C. fornicata*, previously fixed and attached to microscope slides. For hybridisation, only 3 μl of probe in hybridisation buffer were used, while incubation was carried overnight in a humid chamber at 37°C. The samples were washed by exposing them to progressively higher concentrations of 5X SSCT in wash buffer (Molecular Instruments) until reaching 100% 5X SSCT at room temperature. Incubation of samples in amplification buffer and snap-cooling of H1 (8 μl) and H2 (8 μl) were performed identically to the whole-mount procedure. After incubation, H1 and H2 were mixed in amplification buffer and added to the samples. Samples were incubated overnight in a humid chamber left in dark at room temperature. Following incubation, slides were washed in dark using 5X SSCT at room temperature and mounted using DAPI Fluoromount-G (Southern Biotech, 0100). Imaging was processed identically to *C. fornicata* whole-mount samples. After imaging, adult haemocyte samples were decoverslipped (overnight in PBS 4°C to remove the mounting media) and counterstained with May Grünwald Giemsa Stain Kit (Atom Scientific, RRSK27). Cells were washed with distilled water, then May Grünwald stain was applied for 10 minutes. The stain was removed and Giemsa stain was applied for 10 minutes. The staining was removed by submerging the slides in Sorensens buffer pH 6.8. The slides were dehydrated by submerging them twice for 20 seconds in ethanol 95% first and ethanol 100% second. Subsequently, slides were submerged in histosol twice for 5 minutes before samples were mounted using DPX (Merck, 06522) and left to dry under fume hood overnight. Imaging was performed using a Zeiss Observer.Z1 inverted microscope using 40x and 63x objectives. Images were acquired manually in multiple Z-planes using Zen Blue software and rendered in Helicon Focus 8.

Validation of the haemocyte-expressed serpin *mg-spb6* was achieved by applying following the protocol for Gold HCR-ISH (Molecular Instruments) in juvenile individuals of *M. gigas*. Oyster juveniles fixed and stored in High-SDS-hybridisation buffer at −20°C were thawed to 37°C. Single juveniles were pre-hybridised in 1.5 ml of HiFi Probe Hybridisation Buffer (Molecular Instruments). For hybridisation, 15 µl of probe in hybridisation buffer were used, and samples were incubated for 3 days at 37°C. Following incubation, samples were washed using 1X Probe Wash Buffer (Molecular Instruments) at 37°C. Incubation of samples in amplification buffer and snap-cooling H1 (15 μl) and H2 (15 μl) were performed identically as previously described. H1 and H2 were mixed in Gold Amplifier Buffer (Molecular Instruments), added to the samples and incubated in dark at room temperature overnight. After incubation, samples were washed using Gold Amplifier Wash Buffer (Molecular Instruments). Gill dissections of 2mm x 2mm were taken from HCR-ISH treated samples, mounted using DAPI Fluoromount-G and incubated at 4°C overnight. Imaging was processed identically to *C. fornicata* whole-mount samples.

To determine haemocyte expression of *bs-serpin* in *B. stephanieae*, HCR-ISH was performed on 8 μm thick paraffin sections following the methods from Choi et al., 2018 with the modifications and probe design described in Goodheart et al. (2025). HCR-ISH samples were imaged on a Zeiss LSM 710 inverted confocal microscope at the Microscopy and Imaging Facility at the American Museum of Natural History, and images were processed with ImageJ FIJI.

## Acknowledgements

We thank the Iain Fraser Cytometry Centre (IFCC) at the University of Aberdeen for technical support with cytometry and FACS; the Centre for Genome-Enabled Biology and Medicine (CGEBM) at the University of Aberdeen for technical support with 10x Genomics library preparation and sequencing; Stephen Clark at the Babraham Institute for bulk *C. fornicata* RNA-seq library preparation; Ellen Smith at the University of Aberdeen for preliminary single cell data analyses; Patrick Tschopp at the University of Basel for discussion on early versions of analyses in this paper; Andrew Gillis at the Marine Biological Laboratory and Elia Benito-Gutierrez at Genentech for support with disassociation protocol; all members of the Sleight Lab at the University of Aberdeen for technical input and intellectual discussion of this work.

## Authors’ Contributions

V.A.S conceived the study and designed the experiments. K.K generated cell dissociations and performed FACS. J.S advised on all aspects of single cell data generation and analysis. C.M.S performed the *C. fornicata* HCR-ISH and haemocyte experiments. C.M.S performed all bioinformatic and phylogenetic analyses. M.L.R generated and assembled the *C. fornicata* transcriptome. D.A.S.-D advised on single cell bioinformatic pipelines. R.N.L.-A, J.A.G, P.S.D and T.P.B contributed samples and performed cross-species experiments in *B. stephanieae* and *M. gigas*. C.M.S prepared the figures and drafted the manuscript. V.A.S supervised the study, acquired funding and revised the manuscript. T.P.B, T.R, S.A.M.M, I.C and J.S contributed to funding acquisition and project supervision. All authors interpreted the results, reviewed and edited the manuscript, and approved the final version.

