## Supplementary Information for "Gastropod cell atlas reveals serpin-expressing haemocytes as an ancient signature of protostome innate immunity"

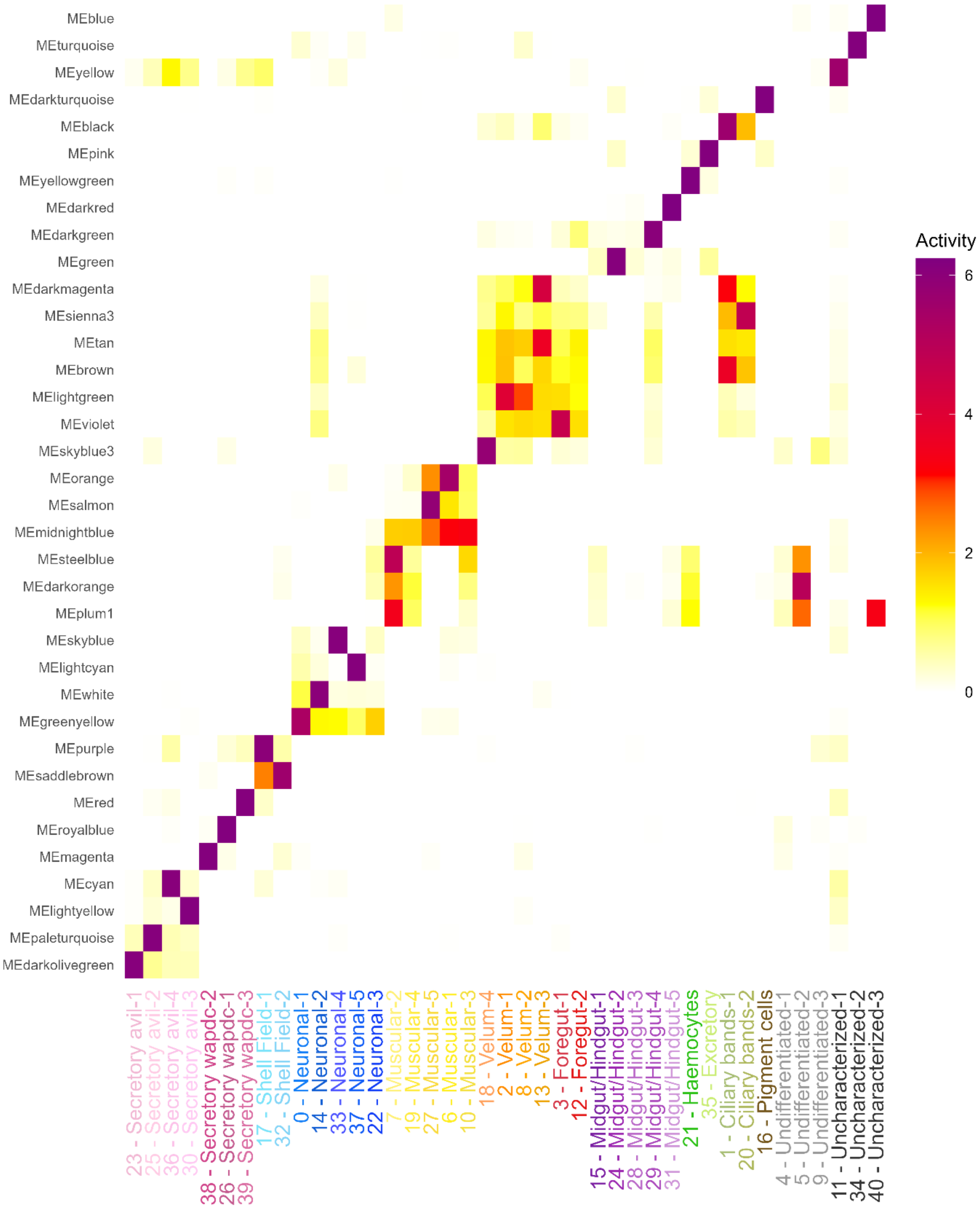



**Supplementary Fig. S1.** Module activity heatmap from WGCNA of the single-cell atlas clusters.

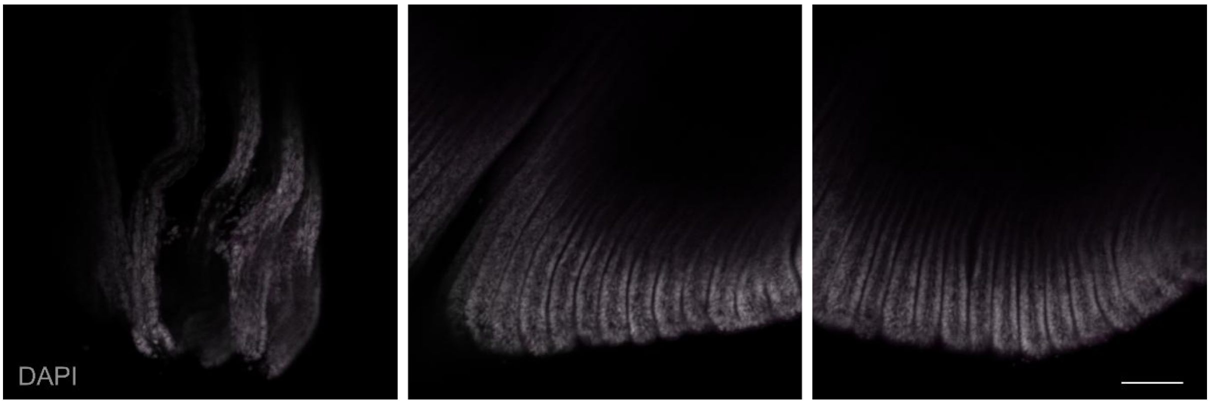


**Supplementary Fig. S2.** Negative no probe controls of Gold HCR-ISH of gills from *Magallana gigas*. DAPI-stained nuclei are showed in grey. Scale bar 40 um.

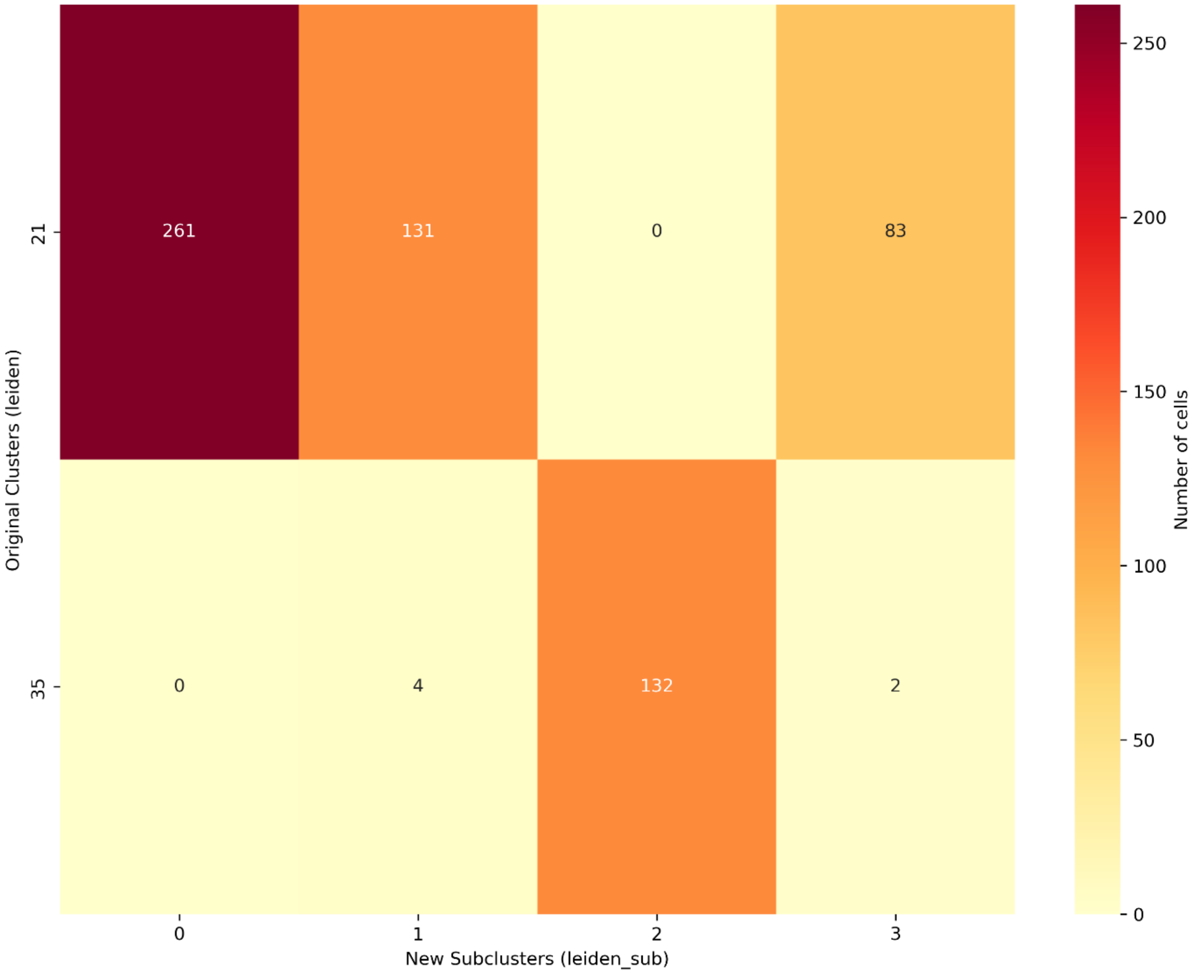


**Supplementary Fig. S3**. Original cluster source of subclusters generated by reclustering of haemocytes and excretory populations. Heatmap indicates number of cells from each cluster composing each subcluster.

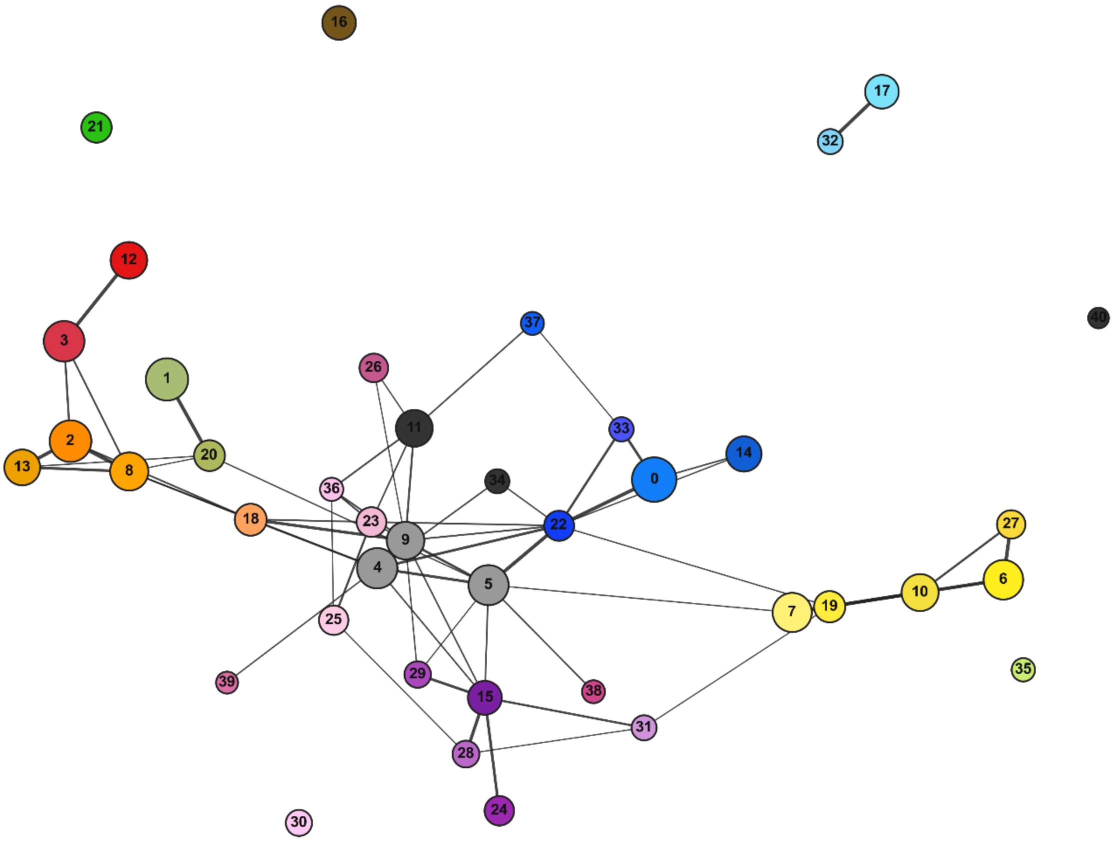


**Supplementary Fig. S4.** Global PAGA analysis for single-cell clusters from atlas. Circles indicate clusters and edge thickness directly correlates to connectivity scores. Threshold = 2.5.

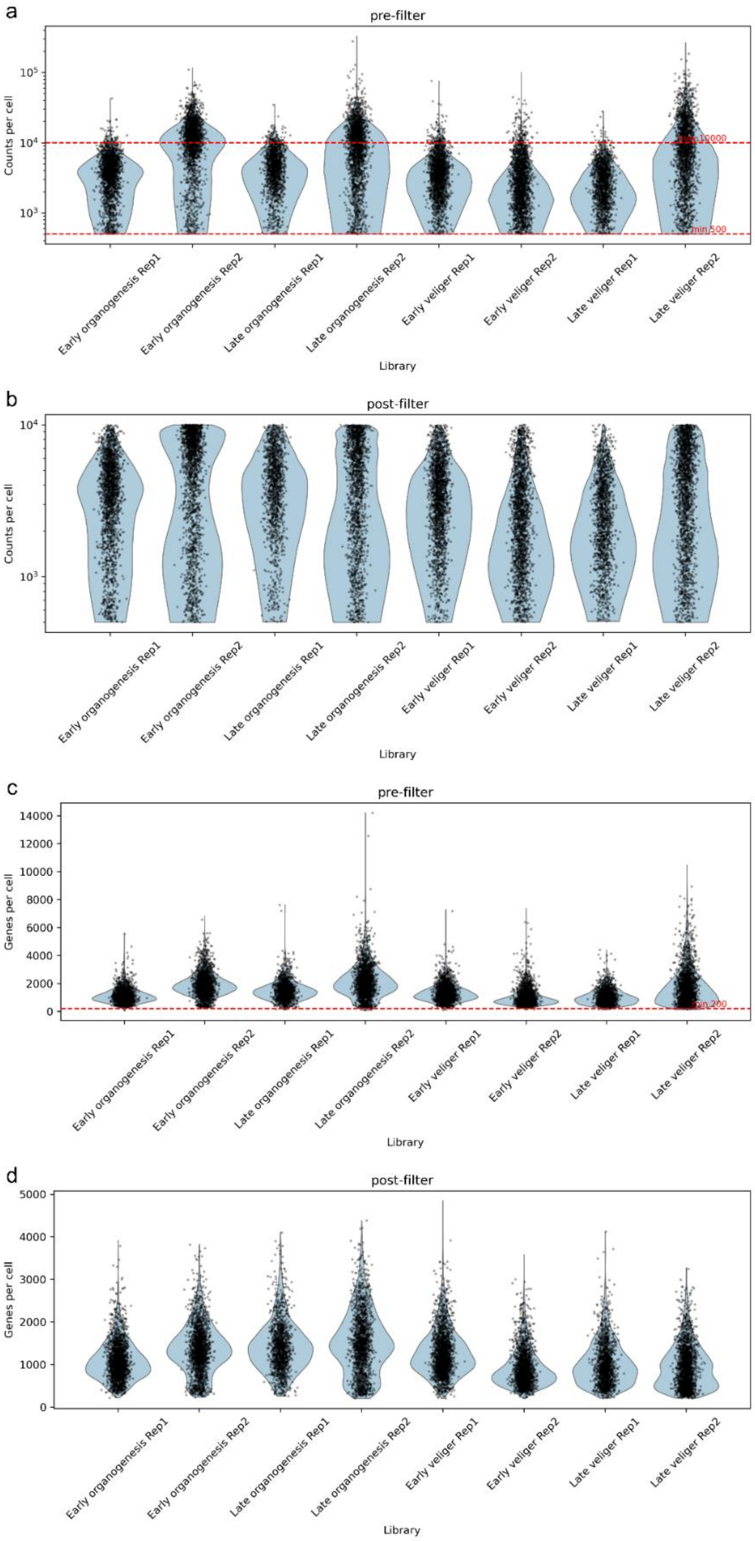


**Supplementary Fig. S5.** Distribution of genes and counts per cell, per library, pre-filter and post-filter. **a**, Distribution of counts per cell in each library. Red lines indicate filtering thresholds. **b**, Counts per cell in each library after filtering for counts and genes per cell. **c**, Distribution of genes per cell in each library. Red lines indicate filtering thresholds. **d**, Counts per cell in each library after filtering for counts and genes per cell.

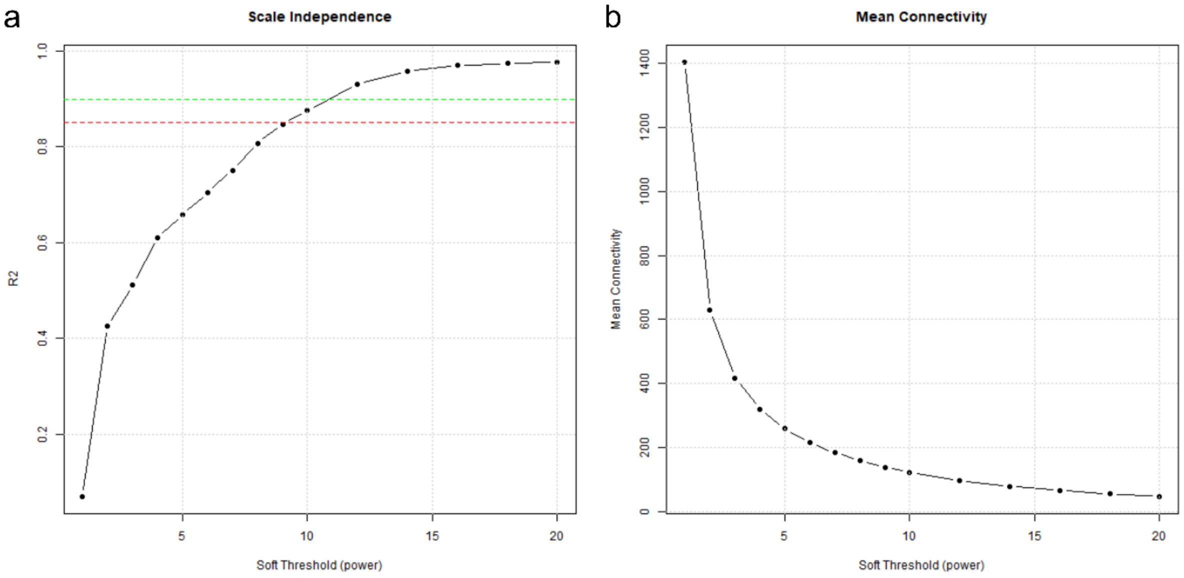


**Supplementary Fig. S6.** Soft-threshold selection for WGCNA. **a**, Scale Free Topology Model was conducted to decide the soft threshold for the analysis. **b**, Mean conectivty of the network was evaluated by testing different thresholds.

### Supplementary files – in supplementary_files.zip

**Supplementary File S1.** Summary of mapping and sequencing statistics from Cell Ranger. This table presents key metrics from the Cell Ranger pipeline, including estimated cell counts, gene and UMI detection, and sequencing saturation. These values reflect the quality and depth of the single-cell RNA-seq data and support the construction of a reliable cell atlas.

**Supplementary File S2.** WGCNA modules annotation. Genes detected in each of the 39 modules are presented along with their corresponding annotations.

**Supplementary File S3.** Single-cell atlas cluster annotation. Genes detected in each of the 41 clusters from the global atlas are presented along with their corresponding annotations. Genes are sorted from highest to lowest scaled expression in Log2FC.

**Supplementary File S4.** Detailed list of genes detected in each intersection from the Venn diagram between larval haemocytes, adult haemocytes and excretory cells.

**Supplementary File S5.** Serpins from the different protostome species used in this paper, detected through jackhmmer and hmmsearch. Accession numbers match protein/transcript predicition from each species reference genome/transcriptome.

**Supplementary File S6.** Adult haemocytes upregulated genes in molluscs. Marker genes candidates from adult haemocytes of *B. glabrata*, *C. fornicata*, *M. gigas*, *M. yessoensis* and *T. granosa* obtained by differential expression analysis against adult mantle are shown in this table. Genes are sorted by Log2FC from most upregulated in haemocytes to most downregulated in haemocytes.

**Supplementary File S7.** Subset for haemocytes and excretory populations. Genes detected in each of the 4 subclusters from the focused subset for haemocytes and excretory populations are presented along with their corresponding annotations. Genes are sorted from highest to lowest scaled expression Log2FC.

**Supplementary File S8.** Map of gene names to transcript ids in *C. fornicata*. Genes used in the analysis are included with their matching transcript ids. Gene names denoted with cf- were characterised by HCR-ISH.

### Supplementary extended methods

#### Experimental design and animal sampling

##### Sampling of *Crepidula fornicata* embryos and larvae for whole-mount HCR-ISH

*Crepidula fornicata* larvae at post-gastrulation (~125 hpf), early organogenesis (~170 hpf), late organogenesis (~200 hpf), early veliger (~230 hpf) and late veliger (~290 hpf) were sampled by relaxing them in a saturated chlorobutanol solution and then fixed by incubating them in PFA 4% in 0.2 µm Filtered Sea Water (FSW) at 4°C overnight in gentle rocker. After incubation, PFA 4% in FSW was removed and samples were stored in High-SDS-hybridisation buffer at -20°C. High-SDS-hybridisation buffer was prepared by dissolving 20× SSC (25% v/v) (Merck Life Sciences, S6639), heparin (0.2 mg/mL) (Merck, H4784-250MG) and yeast RNA (5 mg/mL) (Merck, R8759-2000) in RNAse-free water. Once the solution was homogeneous, formamide (50% v/v, molecular grade) (Fisher, 10796834) and 10% SDS (25% v/v) (Merck, L3771-100G) were added.

#### Cell dissociation and FACS

#### Cell dissociation using enzymatic mix

Each developmental stage sample from *C. fornicata* was disassociated into suspensions of single cells and then fixed using a modified version of the ACME protocol (García-Castro et al., 2021). For each sample, the content of 10 embryo capsules (from a single adult female snail) with ~200 embryos each capsule was rinsed with 0.2 µm filtered artificial seawater (FASW) and collected in a 15 mL Falcon tube (Fisher). For the late veliger stage samples, larvae were compressed between two glass slides to break the larval shells, before being rinsed into a falcon tube. All disassociation solutions were 0.45 µm filtered and made with high-grade molecular reagents free from RNAse and DNAse contamination. The disassociation used a two-step mix of gentle enzymes to break up the tissue. FSW was removed from the embryos and replaced with the first enzyme mixture (800 µL): Elastase (final concentration 5 U/mL, Merck), collagenase (final concentration 4 mg/mL, Merck), dispase (final concentration 1 U/mL, Merck) and hyaluronidase (final concentration 600 U/mL, Merck). This first enzyme mixture was combined in a marine snail-modified Phosphate-Buffered Saline (termed sPBS): 50 mL of Dulbecco’s PBS (Merck) with NaCl (14 mg/mL, Merck), Trimethylamine-N-oxide dihydrate (4 mg/mL, Merck) and BSA (10 mg/mL, Merck). Each sample was incubated in the first enzymatic mixture for 5-6 minutes at room temperature with gentle agitation by wide-bore pipetting. A second enzyme mixture was added directly into the first. Trypsin 2.5% (4.9 mg/mL, Fisher) and EDTA (3.65 mg/mL, Merck) were combined in sPBS and 800 µL was added to the sample. The second enzyme mixture was incubated for 11-25 minutes at room temperature and mixed with more gentle pipetting (depending on stage, until complete disassembly of tissue observed).

#### Fluorescence-Activated Cell Sorting (FACS)

The cryopreserved ACME-fixed samples were gently thawed on ice and centrifuged (1000 g, 4°C, 5 minutes). For each sample, the pellet was washed using sPBS to remove any traces of DMSO and resuspended in a staining solution consisting of 225 µL of sPBS supplemented with 1% BSA, 75 µL of Concanavalin-A conjugated with Alexa Fluor 488 (250 µg/mL working solution, Invitrogen), and 1 µL of the nuclear dye DRAQ5 (5 mM stock solution, eBioscience). Cells were stained in the dark, on ice for 30-45 minutes and either visualised on an Attune NxT or sorted. Cells were sorted into clean single cell suspensions, free of debris and doublets, using a BD Influx™ cell sorter at the University of Aberdeen Iain Fraser Cytometry Centre (Core Facility). Before cell sorting, the instrument was thoroughly decontaminated using bleach and cooled, and injection and collection chambers were held at 4°C. Cell sorting was performed on a BD InFlux v7 cell sorter using BD FACS Software v1.2.0.142 (BD Biosciences). Nozzle size and sheath pressure were manually configured at the time of sorting but were not captured in the experiment metadata. DRAQ5-positive, Concanavalin-A-positive single-cells were collected in 1.5 mL centrifuge tubes with 100 µL of sPBS, obtaining up to 110,000 cells per tube (30,000-110,000). Cells were gently pelleted and resuspended in 900 µL of sPBS and 100 µL of DMSO, then cryopreserved at -80°C.

#### 10x Genomics library preparation and sequencing

##### Library preparation

After cell sorting and storage at -80°C, an aliquot from each sample was taken, assuring that it carried around 10,000 suspended cells depending on the final concentration of each sample after FACs. To ensure RNA had not degraded through disassociation, fixation, FACS or storage, trial RNA extractions were performed on the sample aliquots to assess RNA integrity numbers using an Agilent TapeStation. The remaining cells from each tube were centrifuged (1000 g, 4°C, 5 minutes) and rinsed twice using sPBS, resuspending the samples. The samples were pelleted once more (1000 g, 4°C, 5 minutes) and then resuspended in ice cold sPBS. The aliquots for resuspensions were such that the final concentration in each tube was 1,200 cells/µL.

Each tube with a suspension of 1,200 cells/µL in sPBS was used to generate Single-cell RNA-seq libraries through the 10x Genomics Chromium Single Cell 3′ Gene Expression v3.1 kit (10x Genomics), following the protocol of the manufacturer for GEM (Gel Bead-in-Emulsion) generation, reverse transcription, cDNA amplification, and purification.

#### Spatial marker gene validation by HCR-ISH

##### Whole-mount HCR-ISH in *Crepidula fornicata* embryos and larvae

HCR-ISH in *Crepidula fornicata* was carried out using v3.0 HCR. For whole-mount hybridisation of *Crepidula fornicata* embryos, samples stored in high-SDS hybridisation buffer were thawed at room temperature and then warmed to 37°C until any SDS precipitate had dissolved. The hybridisation buffer was removed, and embryos were prehybridised in 150 µL of hybridization buffer (Molecular Instruments) for 30 minutes at 37°C. v3.0 HCR probes stored at -20°C were thawed and probe solutions were prepared by diluting probes in hybridization buffer. For the *cf-spi2* and *cf-brp* probes, 5 µL of probe were added to 145 µL of hybridization buffer. For the remaining probes (*cf-7b2*, *cf-smp1*, *cf-gscosl* and *cf-hhex*), 3 µL of probe were added to 147 µL of hybridization buffer. Samples were incubated in the probe solution for 3 days at 37°C. After hybridisation, the probe solution was removed and samples were consecutively washed in wash buffer (Molecular Instruments) warmed to 37°C to remove unbound probe: 5 minutes twice, 15 minutes twice, 30 minutes twice and 60 minutes once. For amplification, volumes of hairpins H1 and H2 equal to their corresponding probe volume were heated individually at 95°C for 90 seconds and snap-cooled in dark at room temperature for 30 minutes. Samples were washed twice for 5 minutes in 5x saline sodium citrate with Tween-20 (5X SSCT) at room temperature. Samples were next pre-incubated in amplification buffer (Molecular Instruments) for 25 minutes at room temperature were pre-incubated in amplification buffer (Molecular Instruments) for 25 minutes at room temperature. Immediately after incubation, the amplification solution was prepared. Snap-cooled hairpins H1 and H2 were mixed with 150 µL of Molecular Instruments Amplification Buffer. Following pre-incubation, the buffer was removed from the samples and replaced with 150 µL of fresh hairpin-amplification buffer mix. Samples were incubated overnight in the amplification solution at room temperature in the dark. The following day, samples were washed in 5x SSCT buffer: 5 minutes twice, 15 minutes twice and 30 minutes twice, and finally stored at 4-5°C in the dark until imaging. Samples were mounted in DAPI Fluoromount-G (Southern Biotech, 0100-20) and placed between two 22 x 60 mm glass coverslips, with two 18 x 18 mm coverslips glued at both ends of the long coverslips used as spacers to prevent compression.

#### HCR-ISH in *Crepidula fornicata* adult haemocytes

To apply the HCR-ISH protocol in adult haemocytes, an alternative version adapted for samples in microscopy slides was used. The slides were pre-hybridized by adding 2 ml of HCR hybridization buffer (Molecular Instruments) on top of the samples and incubating them for 30 minutes at 37°C. Meanwhile, 3 µl of probe for *cf-spi2* were diluted in 300 µl of hybridization buffer for each sample. After pre-hybridization, hybridization buffer was removed, and 250 µl of the probe dilution were added on top of each sample. Samples were incubated overnight in a humid chamber at 37°C. After incubation, the probe solution was removed from the slides and samples were washed in Coplin jars with wash buffer at 37°C. Afterwards, the slides were exposed to sequential washes of 15 minutes each in a decreasing mix of wash buffer and SSCT at 37°C: 75% wash buffer + 25% 5X SSCT, 50% wash buffer + 50% 5X SSCT, 25% wash buffer + 75% 5X SSCT. The slides were then washed once in 5X SSCT at 37°C and left in 5X SSCT at room temperature. Subsequently, 8 µl aliquots of hairpins H1 and H2 were snap-cooled as previously described. Meanwhile, 2.5 ml of HCR amplification buffer were added on top of each slide and incubated in a humid chamber at room temperature for 30 minutes. After incubation, snap-cooled hairpins were mixed and diluted in 200 µl of amplification buffer at room temperature, then added on top of each sample. Samples were incubated overnight in a humid chamber left in dark at room temperature. Following incubation, slides were washed four times in dark using 5X SSCT at room temperature: for 5 minutes, 15 minutes, 15 minutes and 5 minutes, then 5X SSCT was removed and the samples were mounted using DAPI Fluoromount-G.

#### Whole-mount HCR-ISH in *Magallana gigas* juveniles

Whole-mount HCR-ISH in *Magallana gigas* juveniles was carried out using Gold HCR chemistry. Fixed oyster juveniles stored in High-SDS-hybridization buffer at -20°C were thawed to 37°C and introduced into 2 ml microfuge tubes, with only one individual per tube. Juveniles were pre-hybridised in 1.5 ml of HiFi Probe Hybridization Buffer (Molecular Instruments) 30 minutes at 37°C. Meanwhile, a probe solution was prepared by thawing Gold HCR probe *mg-spb6* and diluting 15 µl of it in 735 µl of hybridization buffer. After pre-hybridisation, the buffer was removed and juveniles were incubated in the probe solution for 3 days at 37°C. Following incubation, probe solution was removed and samples were washed five times for 15 minutes per wash using 1X Probe Wash Buffer (Molecular Instruments) at 37°C. Afterwards, wash buffer was removed and 750 µl of Gold Amplifier Buffer (Molecular Instruments) were added to each sample, then incubated for 30 minutes at room temperature. Meanwhile, 15 µl aliquots of hairpins were snap-cooled as previously described. Subsequently, amplifier buffer was removed from the samples, H1 and H2 were mixed and diluted to 750 µl with amplifier buffer, and the hairpin mix was added to the samples. Samples in the hairpin mix were incubated in dark at room temperature overnight. After incubation, samples were washed five times for 15 minutes per wash using Gold Amplifier Wash Buffer (Molecular Instruments). Gills dissections of 2mm x 2mm were taken from HCR-ISH treated samples and then mounted using DAPI Fluoromount-G. Mounted samples were incubated at 4°C overnight.

#### Haematological staining using MGG in *Crepidula fornicata* adult haemocytes

Histological staining was applied to slides containing haemocytes previously processed for HCR-ISH. HCR-ISH processed slides were incubated overnight in PBS 4°C to remove the mounting. After incubation, all steps from the protocol were performed at room temperature and using reagents contained in the May Grünwald Giemsa Stain Kit (Atom Scientific, RRSK27). The slides were washed with distilled water and then stained applying diluted May Grünwald for 10 minutes. The stain was removed by tipping it off the slide, then diluted Giemsa stain was applied for 10 minutes. After staining, the slides were submerged in Sorensens buffer pH 6.8 to remove any excess staining solution. The slides were dehydrated by submerging them twice in ethanol 95% for 20 seconds and twice in ethanol 100% for 20 seconds. Subsequently, clearing was done by submerging the dehydrated slides in histosol twice for 5 minutes. Finally, samples were mounted using DPX (Merck, 06522) and left to dry under fume hood overnight. Imaging was performed on a Zeiss Observer.Z1 inverted microscope using a 40x objective and a 63x oil immersion objective. Images were acquired using ZenBlue software and processed in Helicon Focus 8 to simulate Z-stacks.
